# *editha*: a low-cost, no-code workflow for digitising written biodiversity records with vision-language models

**DOI:** 10.64898/2026.12.21.775822

**Authors:** Christina Panagaki, Bianca Sarcani, Karla Flores Vázquez, Gabriela Montejo-Kovacevich

**Affiliations:** Department of Ecology and Genetics, Evolutionary Biology Centre, Uppsala University, Norbyvägen 18D, 752 36 Uppsala, Sweden; Science for Life Laboratory (SciLifeLab), Uppsala University, Uppsala, Sweden

**Keywords:** artificial intelligence, biodiversity informatics, Darwin Core, digitisation, handwriting recognition, natural history collections, optical character recognition, specimen labels

## Abstract

1. Millions of biodiversity records are held as text on specimen labels, field notebooks and archive pages, and transcribing them by hand remains slow and costly. Vision-language models, a type of artificial intelligence (AI), can read both printed and handwritten text, yet few tools let non-programmers use them, and little is known about how their errors carry into the final records or how these errors can be found.
2. We present *editha*, an open-source, no-code workflow that turns text in images into database-ready records, such as Darwin Core records for GBIF. Browser-based apps guide users through finding and cropping text with an AI detector they train themselves, transcribing it verbatim with a vision-language model, structuring it into fields, and checking values flagged as doubtful. We tested *editha* on 299 Lepidoptera specimens from the Natural History Museum, London, comparing models with a blind human transcriber and conventional optical character recognition (OCR), and on six pages of a butterfly archive.
3. A detector trained on only 20 annotated images detected labels on 299 of 300 specimens. The best models misread 1.8–2.2% of characters, against 0.9% for the human transcriber and about 50% for conventional OCR. Most errors fell on handwriting, and uncorrected reading errors caused far more wrong fields than structuring did. The model’s own uncertainty marks, combined with disagreement between two models, located three quarters of the reading errors while flagging only a tenth of the labels, and checking both the text and the records left as few wrong fields as structuring a perfect transcription. Correcting the model’s text took less than half the time of typing labels from scratch. The workflow cost about USD 12 per 1,000 specimens (excluding flagging) and ran in a sixth of the time needed to transcribe by hand. On the archive pages, 98% of fields were correct, in 1.5 min rather than 54 min by hand.
4. *editha* makes accurate, low-cost transcription available to any collection, whatever its budget or coding experience. Keeping a verbatim transcription allows records to be checked and re-interpreted, and new models can be adopted as they improve. The workflow can help bring the large backlog of untranscribed labels and archives into biodiversity databases.

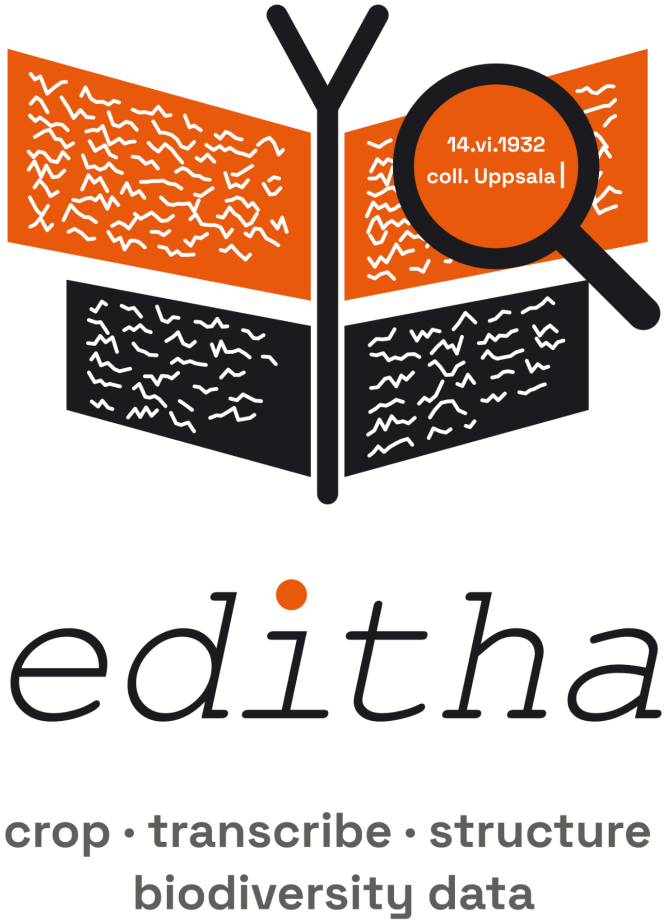

## Introduction

Much of what is known about where and when species occurred exists only as text on paper. It is written on the labels of more than a billion museum objects (Johnson et al., 2023), in collectors’ archives and card catalogues, and in field notebooks. These records form one of the longest time series of biodiversity and underpin studies of range shifts, seasonal timing, invasions and extinction risk (Meineke et al., 2018; Kharouba et al., 2018). Yet they become usable data only once typed into a database and shared, for example through the Global Biodiversity Information Facility (GBIF). Only 16% of the objects in 73 of the largest natural history museums are digitally discoverable (Johnson et al., 2023), and what has been digitised favours charismatic groups over the most diverse ones, such as insects (Troudet et al., 2017).

Photographing these sources is no longer the slow step. Imaging stations process hundreds to more than a thousand specimens per day (Garner et al., 2024; Belot et al., 2026), and a notebook page can be captured with a phone. The slow step is reading the text, which is still mostly done by hand (Walton et al., 2020; Belot et al., 2026). At about 35 s per specimen (Walton et al., 2020), one million specimens would take more than five years of one person’s full-time work. Crowdsourcing spreads this work, but it depends on volunteers and its output still needs checking (Ellwood et al., 2015). The text is also hard to read. Written by many people over two centuries, it may be printed, handwritten or both, and is full of abbreviations and date formats that differ between writers (Ellwood et al., 2015; Belot et al., 2026). Even transcribed text is not yet usable, because it must be sorted into standard fields such as date, locality and collector (Wieczorek et al., 2012). Digitising written records therefore requires both reading the text and structuring it into records.

Several automated pipelines now address parts of this problem. Some combine conventional optical character recognition (OCR) with rule-based or trained text processing, which is inexpensive but works best on printed text (Takano et al., 2024; Belot et al., 2026). Others add language models to correct the text or sort it into fields, sometimes within a chain of purpose-trained models (Weaver et al., 2023; Guralnick et al., 2024; Turnbull et al., 2025), or train a single model to go from image to record (Zacchigna et al., 2026). Each was built for one kind of source, most often herbarium sheets, and handwriting is often left to people. Those built on trained models need new training data for each new source (Abbad et al., 2026), and adapting any of them usually requires programming. Existing pipelines are therefore difficult to transfer and remain out of reach for most users without programming experience.

General-purpose models that accept both images and text, called vision-language models, offer an alternative. They read printed and handwritten text directly from an image and follow written instructions rather than training examples, so the same model can in principle read a label, an archive page or a notebook. However, they make errors, often without signalling uncertainty (Zhang et al., 2026). How well they could replace manual transcription is hard to judge from published studies. Most use a human transcription as the reference, so human accuracy on the same task is rarely measured (e.g. Turnbull et al., 2025; Wen, 2026). Few report cost, time or how many records still need checking, and errors in reading and in sorting text into fields are seldom separated. How reading errors propagate into the final record therefore remains poorly understood (Guralnick et al., 2024).

We developed *editha*, a no-code workflow that uses vision-language models to turn text in images into database-ready records (e.g. Darwin Core records for GBIF), from museum labels to archive pages and field notebooks. We tested it on a demanding case, the small typed and handwritten labels of 299 pinned Lepidoptera from the Natural History Museum, London, against a human transcriber, and on six pages of an archive. We ask (1) how accurately the models read text, by writing type and at lower image resolution; (2) how much faster and cheaper the workflow is than transcription by hand; and (3) where manual checking catches the most errors for the least effort. *editha* needs no programming, its reading model needs no training on each collection, and it costs about two cents per record. This puts the digitisation of written biodiversity records within reach of any collection or researcher.

## Methods

### 2.1 *editha*: workflow overview

*editha* turns photographs of written records into a table of checked, standardised records in four steps (Fig. 1; Table S1). Each step runs through a graphical interface, so no programming is needed. Step 0 runs on the user’s computer, and steps 1–3 are combined in a single web page that opens in a browser (Appendix S1; Fig. S1).

- **Step 0, Find and crop (optional)**. A small detection model finds each object that carries text, such as a label in a specimen photograph, and saves it as a separate image (Section 2.3). Only these crops are sent on, which keeps costs down. The step is skipped when each image already shows one text item, such as a scanned archive page.
- **Step 1, Transcribe**. Each image is sent to a vision-language model, which copies the text exactly as written and marks unreadable characters with [?], or with [illegible] where nothing can be read (Section 2.4).
- **Step 2, Structure.** All transcriptions that belong to one record, such as the labels of one specimen, are sent together to a language model, which sorts the text into the fields the user chooses (Section 2.5). One image can also yield several records, as on an archive page (Section 2.8).
- **Step 3, Check**. Output likely to contain errors is flagged and shown next to its equivalent label images for correction (Section 2.6). The rest pass straight to the final table.

**Figure 1.**
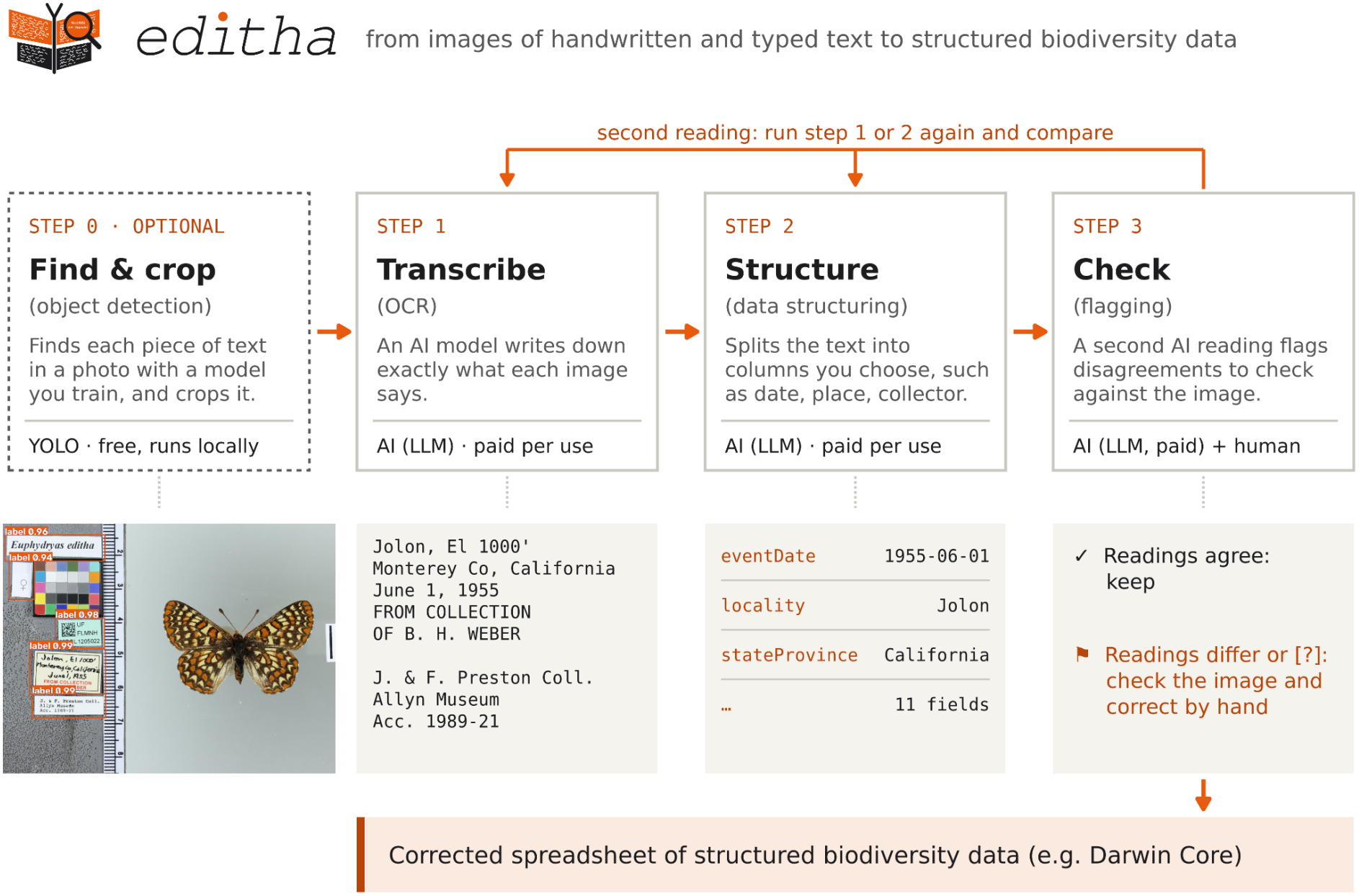
The *editha* workflow, from photograph to checked record. The bottom row follows one specimen through the four steps, and only some of its labels and fields are shown.

Steps 1–3 send each request directly to the model provider (OpenAI) with the user’s own key, and the provider charges per request (Table S3). The model and prompt can be changed, so newer models can be used without changing the workflow. Each run saves a log of the model, prompt, settings and tokens used, so runs can be reported and repeated. Code, applications and a user guide are available at https://montejo-kovacevich-lab.github.io/editha/ and will be archived at Zenodo ([DOI tbc]). The applications were written with the help of Claude (Anthropic), and AI-written code is marked in the repository.

### 2.2 Study material and reference data

We sampled 300 pinned Lepidoptera specimens with whole-specimen photographs from the Natural History Museum, London (NHM), through GBIF (https://doi.org/10.5519/qd.q7pi2m43, accessed 28/09/2026). Specimens were drawn at random but in blocks of consecutive records, so the sample is clustered and does not represent the whole collection (Appendix S2). Full-resolution images (about 83 px mm⁻^1^) were rotated so that the label text lay upright.

Labels were cropped as described in Section 2.3, giving 861 crops from 299 specimens. Each crop was manually tagged as typed (587), mixed typed and handwritten (175) or handwritten (99) (Fig. S2).

Specimens were split at random into a development set (50 specimens, 141 crops) and a test set (249 specimens, 720 crops). All labels of a specimen stayed in the same set, and writing types were balanced between the sets (Table S2). The development set was used only to choose prompts, models and settings. The test set was not used for any of these choices and provided all results on the final workflow. Eleven test crops showing only a scale bar were excluded.

One of the authors transcribed every crop blind, without seeing the GBIF record, and marked uncertain characters with [?] or [illegible]. On the test set, typing time per label was recorded, with the timer paused for any interruptions. A reference transcription was then made by checking this blind transcription against the label images, the GBIF record and information repeated across labels. Human and model transcriptions were both scored against this reference, which contains no model output (Appendix S2).

### 2.3 Step 0 – Label detection and cropping with YOLO

Labels were cropped before transcription because vision-language models charge by image size, and labels often fill only a small part of a photograph. In the step-0 app, the user draws boxes around labels in a sample of their own images, trains a detector on them and applies it to all images. We used YOLOv8s (Ultralytics, 2024a; Redmon et al., 2016), a mid-sized object detector that runs without specialised hardware (Appendix S3).

To estimate how many images a user needs to annotate, detectors were trained on 10, 20, 40, 80 and 160 images from a second butterfly collection. Each size was trained three times with different images and tested on the same 100 held-out images (Appendix S3). Accuracy was measured as mAP50–95, which rewards both finding each label and drawing its box tightly (Ultralytics, 2024d).

For the NHM specimens, the detector was trained on 20 images with 66 labels. Labels detected with a confidence of at least 0.90 were cropped from the full-resolution images.

### 2.4 Step 1 – Transcription (OCR): model selection and settings

Each label crop was sent as a separate request to the OpenAI API. The prompt asked for an exact transcription without correction, with [?] for each unreadable character and [illegible] where nothing could be read (Appendix S4). Vision-language models do not use conventional optical character recognition, but we call this step OCR and its output OCR text, to separate it from the structuring step.

On the development set we tested six prompts, four models (Terra 6.1, Sol 6.1, Astra 6.0 and Luna 6.0; Table S3), image resolution, reasoning effort and image preprocessing, changing one at a time. Resolution was lowered by shrinking crops to 0.10–0.75× of their original size, and the smallest were also enlarged 2× to test whether this recovered accuracy. A change was kept only if it improved accuracy by more than the variation between repeated runs and was worth its cost.

The settings were fixed before any test results were seen. They were prompt 05, Terra 6.1, original image size and medium reasoning effort. Two models released afterwards, Sol 6.2 and Astra 6.2, were run with the same settings on the development set (four runs each) and on the test set, and the rules for adopting them were set in advance. Astra 6.2 would replace Terra 6.1 if it was more accurate. Sol 6.2 would replace it if it was at most 0.2 points less accurate, and the choice between the two would be made on cost. Terra 6.1 and Astra 6.2 were run three times on the test set and Sol 6.2 twice. Sol 6.2 was also run at 0.25× resolution.

For comparison, the development labels were also read with Tesseract 5.3.4 (through pytesseract 0.3.13, English model) in four settings, as is or preprocessed (greyscale, 2× upscaling and Otsu binarisation), and with automatic page layout or each label read as one block of text, and scored in the same way (Table S4).

### 2.5 Step 2 – Structuring into database records

The structuring step fills whichever fields the user specifies, so records can follow Darwin Core or any other standard. Here, all labels of a specimen were sent together in one request and turned into one Darwin Core record (Wieczorek et al., 2012) with 11 fields, including date, locality, country and collector. The prompt asked the model to use only what was written, to leave a field empty rather than guess, and to give dates in a standard format (full prompt in the repository; Appendix S5).

Two inputs were structured. Structuring the reference transcription shows errors made by the structuring step alone, and structuring OCR text shows how reading errors carry through to the record. Four models at three reasoning efforts were compared on the development set, and Sol 6.1 at low effort was chosen for its consistency, few invented values and low cost.

Reference records were drafted from the reference transcription with Claude (Anthropic), applying the same rules, and every record was then checked by hand against the label images and GBIF.

### 2.6 Step 3 – Check: flagging records for manual review

Flagging directs manual checking to the records most likely to contain errors, instead of checking all of them. A label was flagged after OCR when its text contained [?] or [illegible], or when a second transcription by another model (Terra 6.1) gave different text. A record was flagged after structuring when its text contained [?] or [illegible], when its country, date or locality was empty, or when a second structuring run gave a different result.

We simulated checking at either stage or both, assuming that every flagged item was corrected perfectly. Each flag was judged by the share of labels or records it flagged against the share of errors it caught, compared with checking the same share at random. Checking effort was measured as the percentage of labels that had to be manually looked at.

### 2.7 Performance evaluation and statistical analysis

Transcriptions were scored against the reference after removing case, spaces and punctuation, which cannot be judged reliably on labels (Table 1). The character error rate is the share of reference letters and digits that were read wrongly, missed or added. Characters marked [?] or [illegible] were left out, and an upper bound that counts them as errors is also reported. Dates were scored as correct when day, month and year had the same meaning, however written (e.g. “vii”, “7” and “Jul”).

**Table 1.**
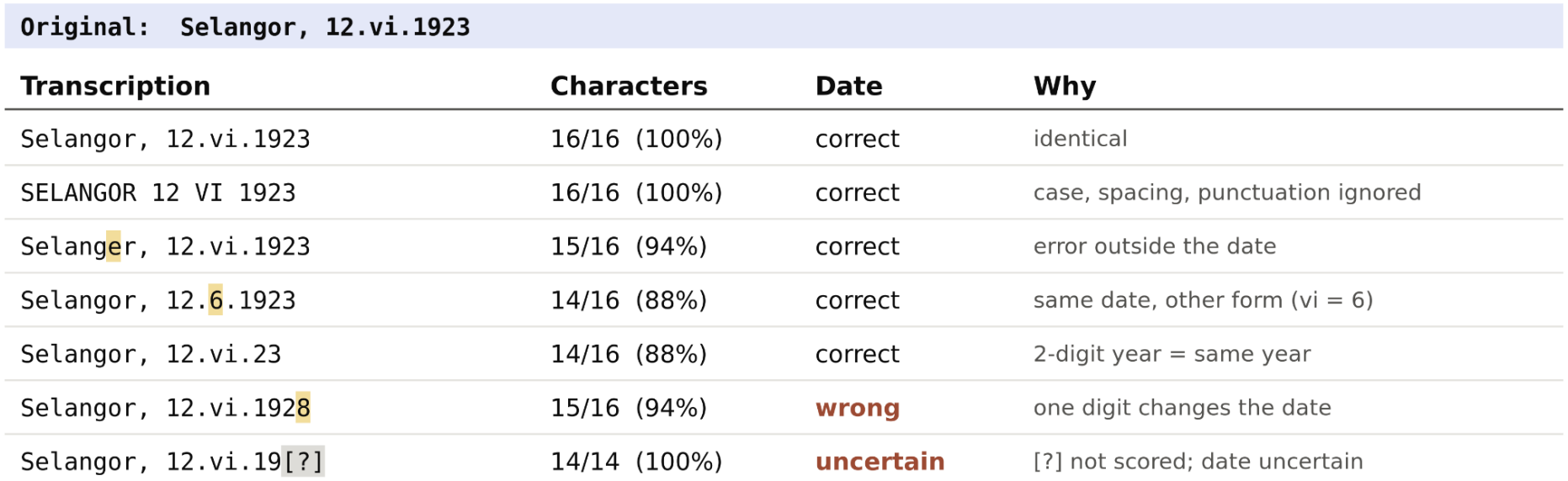
How transcriptions were scored, shown for seven made-up transcriptions of one label line (top). Characters are letters and digits only. Yellow shading marks characters that differ from the original and grey marks [?], which was not scored.

Structured records were compared with the reference records field by field, and each field was scored as correct, wrong, missing or invented. Each wrong field was traced either to a reading error in the OCR text or to the structuring step.

Confidence intervals (95%) came from 2,000 resamples of specimens, and models were compared with 10,000 paired resamples of the same specimens. Running time came from the run logs and cost from the tokens used, at standard prices (Table S3) and at the half price of batch processing. Both were scaled to 1,000 specimens. Human time was the net typing time of the blind transcription. Full scoring rules are given in Appendix S6, and scoring scripts are released with the data.

### 2.8 Test on archival documents

To test a different kind of input source, we ran the workflow on six pages from the Lars Ahlmark butterfly archive (Evolutionsmuseet, Uppsala University). Each page lists the specimens of one species, one per line, giving 114 records in 126 lines, 21 of them handwritten. Pages were cropped to their text block in step 0, with a detector trained on three of the pages. Steps 1–3 were run with Sol 6.2 and the test-set settings, with two changes. Step 2 returned several records per page, and the second reading in step 3 was given a note on the date format. Records had six fields, including catalogue number, locality, date and species. A record was flagged when the second reading of its locality or date differed from the first.

One person typed all pages before any model was run, and this served as the reference. Because a model may read a page column by column, characters were also scored with words compared in any order. Every field of every record was then marked correct or wrong against the page (Appendix S7).

## Results

### 3.1 An open-source AI detector trained on 20 images found nearly all labels

To estimate how many annotated images the label detector needs (step 0, Find and crop; Fig. 1), we trained the YOLOv8s detector on 10 to 160 images of butterfly specimens from a second collection, three times per size, and tested each detector on the same 100 held-out images. Accuracy rose quickly with the number of training images and levelled off at a mAP50–95 of about 0.95 (Fig. S3). Even detectors trained on ten images reached a mAP50–95 of about 0.91, although results with few images varied more depending on which images were annotated. From 80 images on, all three replicates performed alike. On the NHM specimens, a YOLOv8s detector trained on only 20 images found labels on 299 of the 300 specimens. Of the 861 crops it produced, 853 (99%) held exactly one whole label, five held part of a label and three held more than one.

### 3.2 The choice of model mattered more for cost than for accuracy, and images could be shrunk to a quarter of their size

On the development set we compared six vision-language models (step 1, Transcribe; Fig. 1) each run four to six times, with the blind human transcription, all scored against the same reference. Five models read 98.5–99.1% of characters correctly, as well as the human transcriber (99.0%; Fig. 2; Table 2). Only Luna 6.0 was clearly less accurate (93.8%). Dates were harder for all models. The five accurate models read 76–84% of the 47 dates correctly, against 94% for the human and 47% for Luna 6.0. Differences between the five accurate models were within the variation between repeated runs, so none was clearly the most accurate. They differed more in cost, from USD 0.05 to USD 2.93 for the 141 labels, and in running time, from 3.5 to 10.9 min against about 28 min by hand. Other settings mattered little. Raising reasoning effort from medium to high did not lower the error rate (changes of −0.1 to +0.1 points in three models), while lowering it to “low” raised the error rate by 0.1–0.6 points (Fig. S4). Neither image upscaling nor contrast adjustment improved accuracy at original size beyond run-to-run variation, and a short general prompt without collection-specific context did as well as more detailed ones.

**Figure 2.**
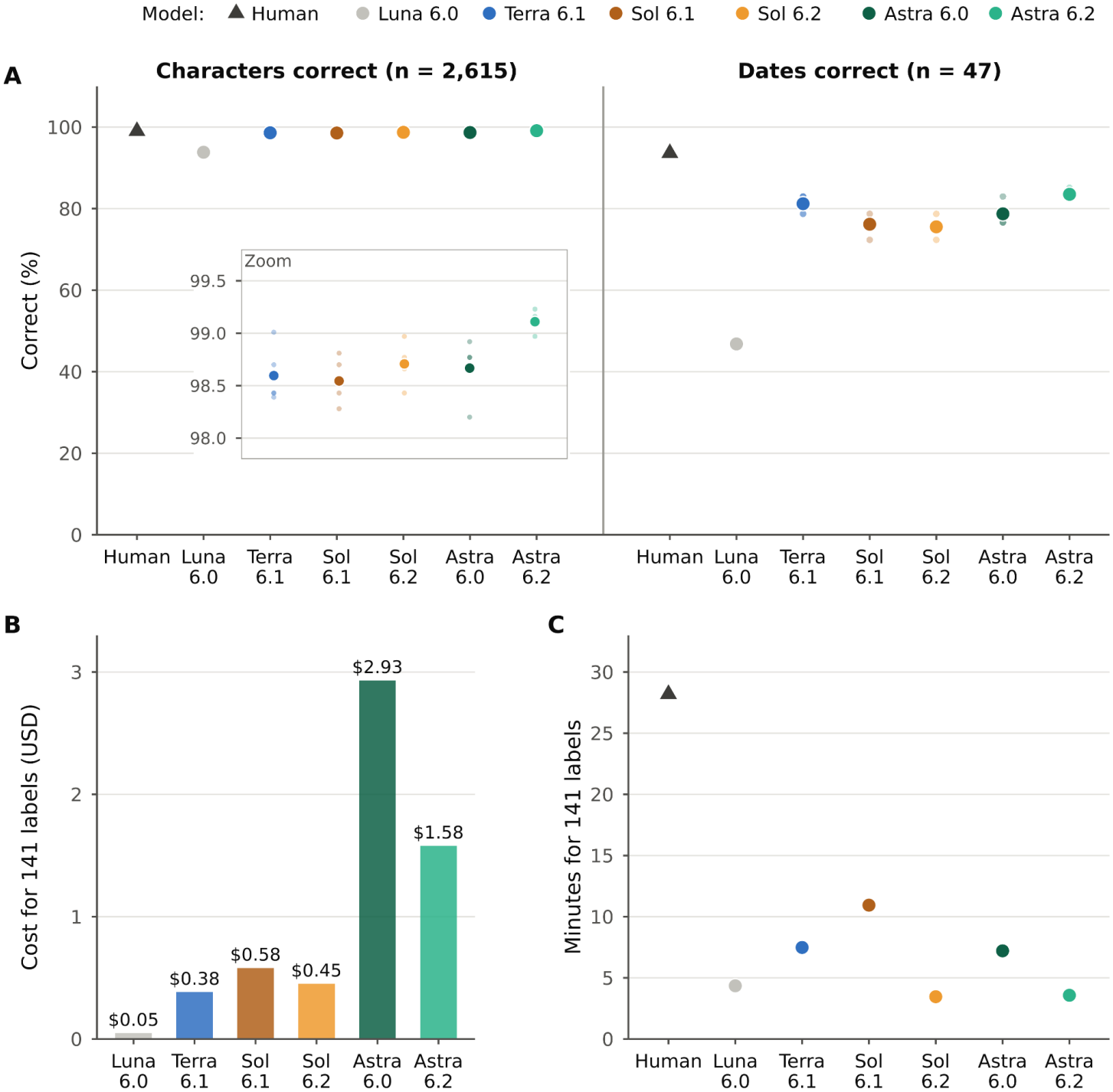
Accuracy, cost and running time of six models on the development set (50 specimens). All models used the same prompt, original image size and medium reasoning effort, with four to six runs each. Large symbols show means and small symbols single runs. Human values come from one blind transcription, with time estimated from the test set.

**Table 2.**
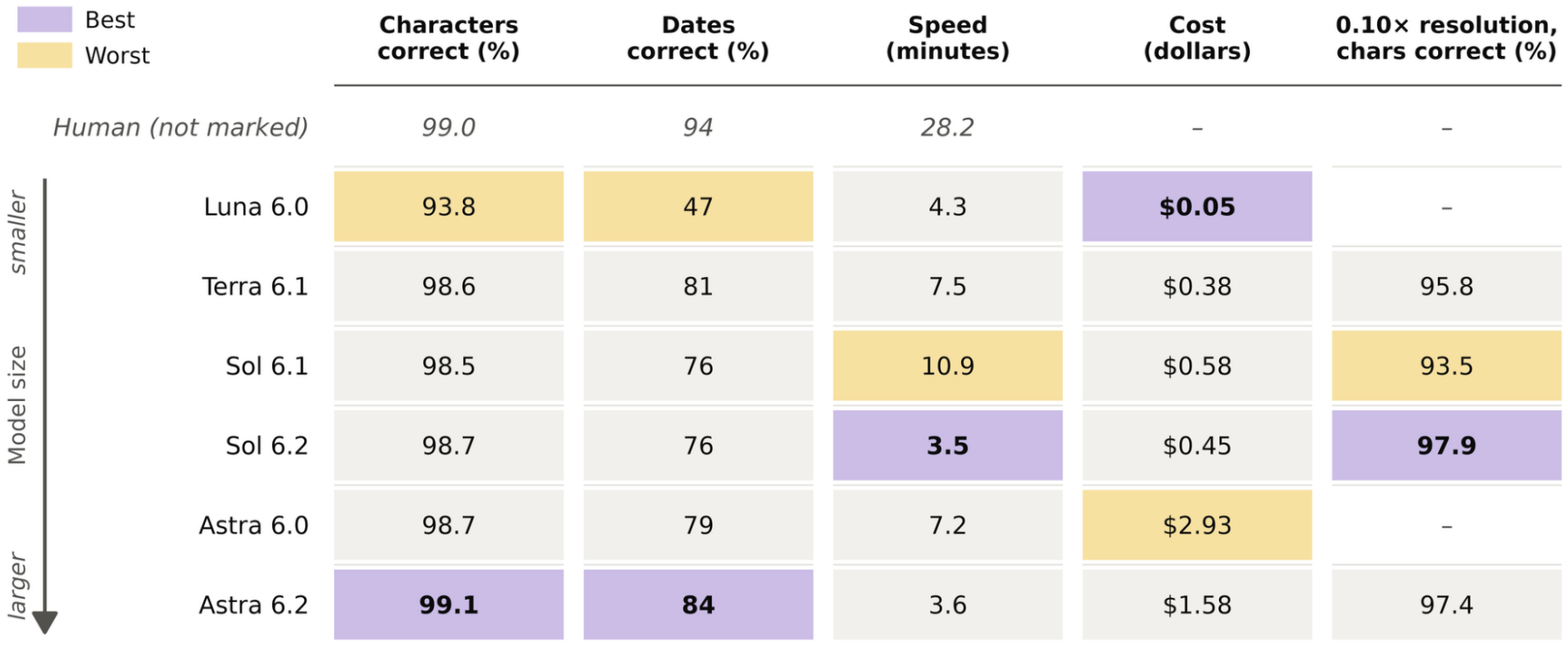
Comparison of six models on the development set (141 labels). Values are means over runs at original image size and medium reasoning effort, with cost at standard prices. The last column gives characters correct at a tenth of the original resolution. Apart from cost, the best value in each column was within run-to-run variation of the next. Dashes mark settings that were not run.

| Best<br>Worst |  | **Characters correct (%)** | **Dates correct (%)** | **Speed (minutes)** | **Cost (dollars)** | **0.10× resolution, chars correct (%)** |
|---|---|---|---|---|---|---|
|  | *Human (not marked)* | *99.0* | *94* | *28.2* | – | – |
| *smaller* | Luna 6.0 | 93.8 | 47 | 4.3 | **\$0.05** | – |
|  | Terra 6.1 | 98.6 | 81 | 7.5 | \$0.38 | 95.8 |
| Model size | Sol 6.1 | 98.5 | 76 | 10.9 | \$0.58 | 93.5 |
|  | Sol 6.2 | 98.7 | 76 | **3.5** | \$0.45 | **97.9** |
|  | Astra 6.0 | 98.7 | 79 | 7.2 | \$2.93 | – |
| *larger* | Astra 6.2 | **99.1** | **84** | 3.6 | \$1.58 | 97.4 |

To test how much image resolution matters, we shrank the label crops to between a tenth and three quarters of their original size and transcribed them again with four models. For three of the four, the character error rate stayed close to its full-size level (0.9–1.4%) down to half of the original resolution (about 42 px mm⁻^1^), and for Terra 6.1 and Sol 6.2 down to a quarter (about 21 px mm⁻^1^, Fig. 3A). At a tenth of the original size, error rates rose to 2.1–6.5% for all four. Upscaling these small images 2× before sending them cut the error rate by 0.9–3.0 points, bringing three of the four models back to within about 0.5 points of full size (Fig. 3B). On the test set, Sol 6.2 at a quarter of the original resolution was as accurate as at full size (error rate 1.94% against 2.18%, a difference of −0.24 points, 95% CI −0.53 to 0.01).

**Figure 3.**
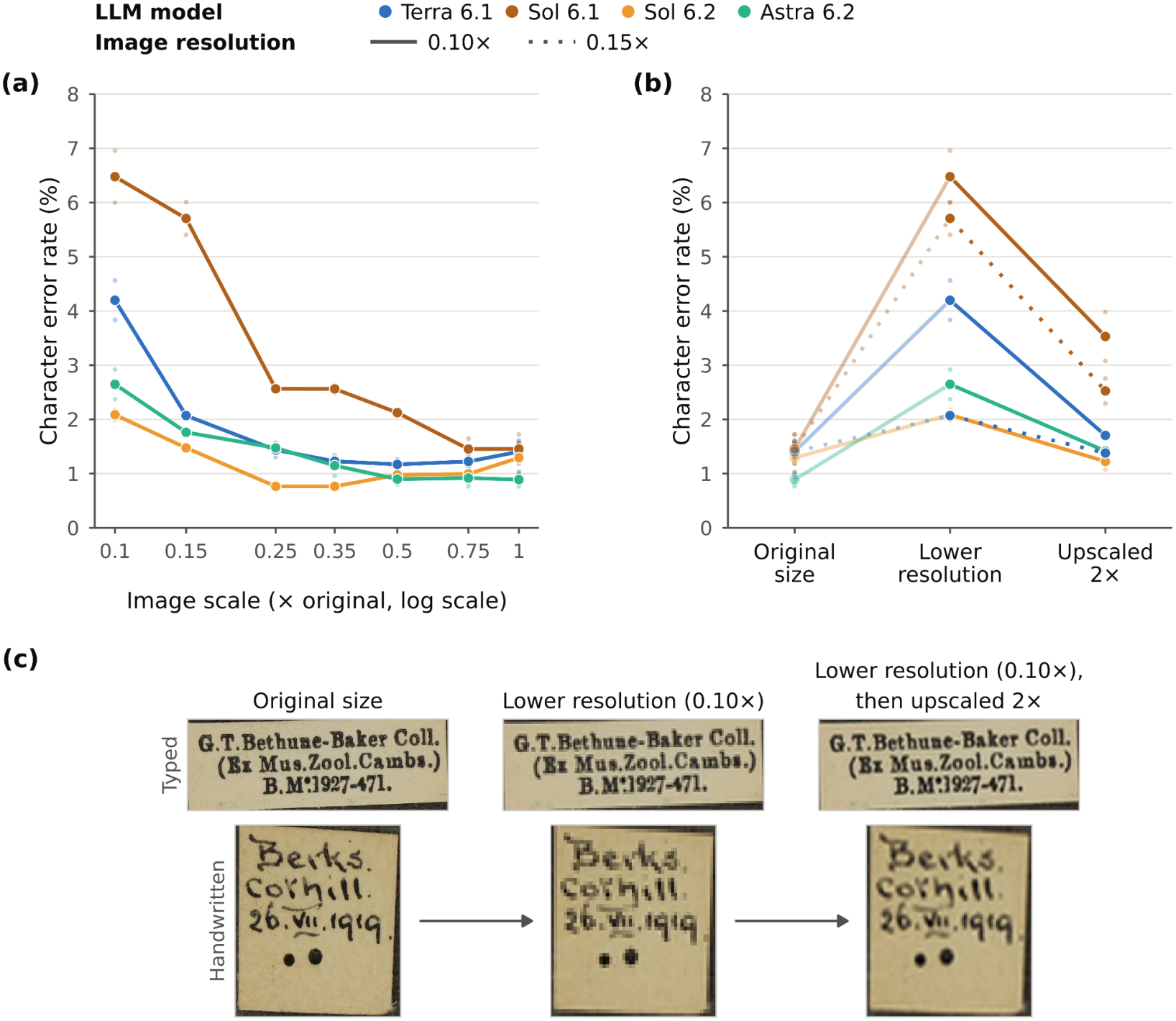
Effect of image resolution on character errors (development set, 141 labels). Crops were shrunk from their original size and, in B, enlarged 2× again before transcription. C shows a typed and a handwritten label as sent to the model. All runs used the same prompt and medium reasoning effort. Large symbols show means of two runs (four to six at original size) and small symbols single runs.

To compare *editha* with conventional optical character recognition (OCR), we read the same 141 development labels with Tesseract, a widely used open-source OCR engine (https://github.com/tesseract-ocr/tesseract). Even in its best setting, Tesseract got about half of all characters wrong (character error rate 48.3%), against 1.3% for Sol 6.2 (Fig. S5; Table S4). Preprocessing the images made it worse. On typed labels its best setting got 24% of characters wrong, against 0.3% for Sol 6.2, and on handwritten labels it produced more wrong characters than the labels held. Its best setting read 6% of dates correctly, against 76% for Sol 6.2.

### 3.3 On new specimens (test set), the models matched the human transcriber on typed labels but not on handwriting

On the test set of 249 new specimens (709 labels), which was not used to choose any settings, we compared three models with the blind human transcription. On typed labels, all three models read 99.3% of characters correctly, against 99.7% for the human (Fig. 4A). The gap widened on mixed labels (97.0–97.8% against 99.1%) and was largest on handwritten labels (89.7–92.8% against 95.4%). Labels containing handwriting (mixed or handwritten) held 76–82% of each model’s character errors, and handwritten labels alone 43–50%. Over all labels, the models read 97.6–98.2% of characters correctly and the human 99.1%. Astra 6.2 was the most accurate model, 0.59 points better than Terra 6.1 (95% CI 0.32–0.87). Sol 6.2 did not differ clearly from Terra 6.1 (0.22 points better, CI −0.13 to 0.56), so under the rules set in advance it became the default model, as the cheaper of the two newer models. Dates followed the same pattern. Astra 6.2 read 93% of the 234 dates correctly, as many as the human (94%), whereas the other two models read 85–87% (Fig. 4B).

**Figure 4.**
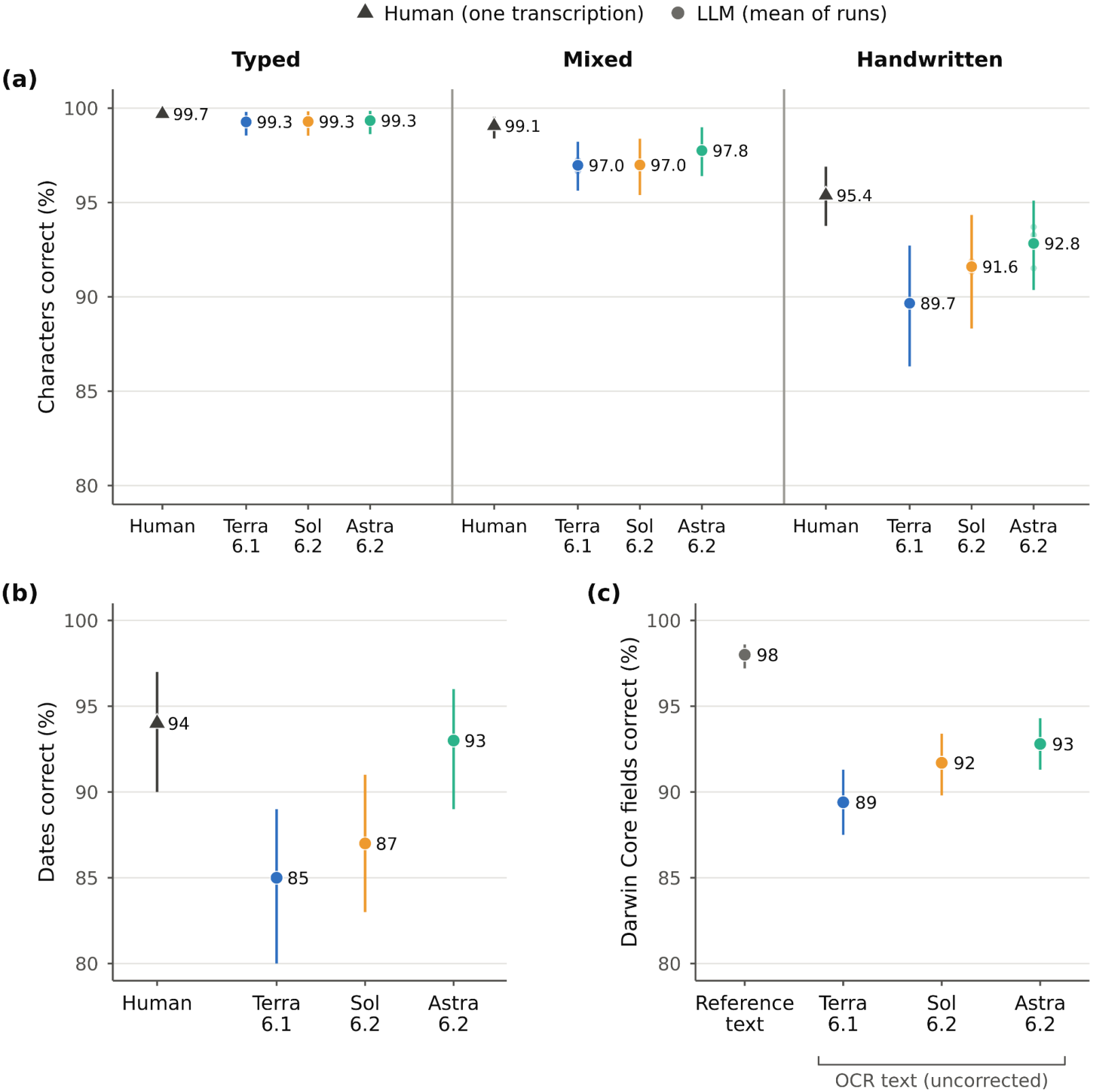
Accuracy of three models and a human transcriber on the test set (249 specimens, 709 labels). In C, records were structured by Sol 6.1 from the reference transcription or from each model’s uncorrected OCR text. Large symbols show means of two or three runs, small symbols single runs and lines 95% confidence intervals from 2,000 specimen resamples.

To see how reading errors affect the final records, we structured each model’s uncorrected OCR text and the reference transcription into 11 Darwin Core fields with Sol 6.1 (step 2, Structure; Fig. 1). From the reference transcription, 98% of the 2,739 fields were correct, but from OCR text only 89–93% were (Fig. 4C). Most errors in the records therefore came from misreading rather than from structuring, which is why manual checking targets the OCR text first (Section 3.4).

### 3.4 Correcting flagged OCR text before structuring cut wrong fields by almost two thirds

We simulated manual checking on the final step (step 3, Check; Fig. 1), in which Sol 6.2 read the labels and Sol 6.1 structured the text, assuming that every flagged label was corrected perfectly. The model’s own [?] and [illegible] marks flagged only 2% of labels and caught 25% of the reading errors (Fig. 5B). Adding labels where a second model (Terra 6.1) read the text differently flagged 11% of labels (77 of 709) and caught 76% of the errors, against about 11% when the same share of labels is checked at random. Correcting these labels before structuring cut wrong fields (fields that were incorrect, missing or invented) from 225 to 86, a reduction of 62% (Fig. 5C). Of the 86 left, 54 were made during structuring and 32 came from reading errors that both models made in the same way, so they were not flagged (Fig. 5D).

**Figure 5.**
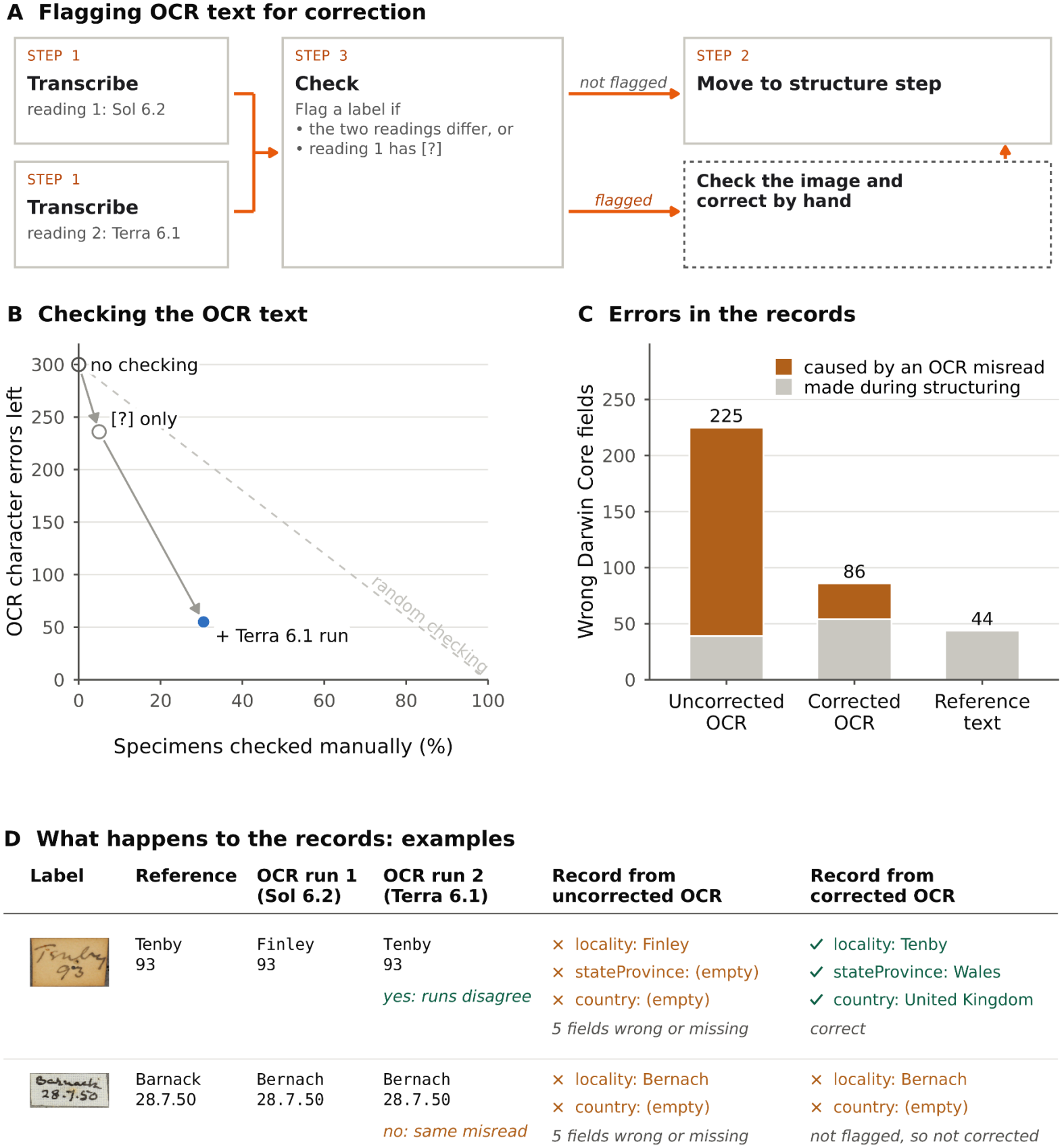
Flagging and correcting OCR text before structuring (test set). (A) Labels read by Sol 6.2 were flagged when their text contained [?] or [illegible], or when a second reading by Terra 6.1 differed, and flagged labels were corrected before structuring by Sol 6.1. The dashed line in B shows checking at random. In C, wrong fields are split by source. D shows two examples of how reading errors carry into the records. Correction was simulated by replacing flagged labels with the reference transcription.

### 3.5 Checking flagged records after structuring could cut wrong fields by more than half

Flags can also be applied after structuring (step 3, Check; Fig. 1), where a whole record is checked against all labels of its specimen. Flagging records with [?] or [illegible] in their text or an empty country, date or locality marked 23% of records (58 of 249) and cut wrong fields from 225 to 89 (Fig. 6B). Adding records where a second structuring run gave a different result marked 33% of records and cut wrong fields to 65, 71% fewer than without checking, against about 151 left by checking the same proportion at random. When the OCR text had already been corrected, the same two flags reduced wrong fields further, from 86 to 49 and then to 40 (Fig. 6C).

**Figure 6.**
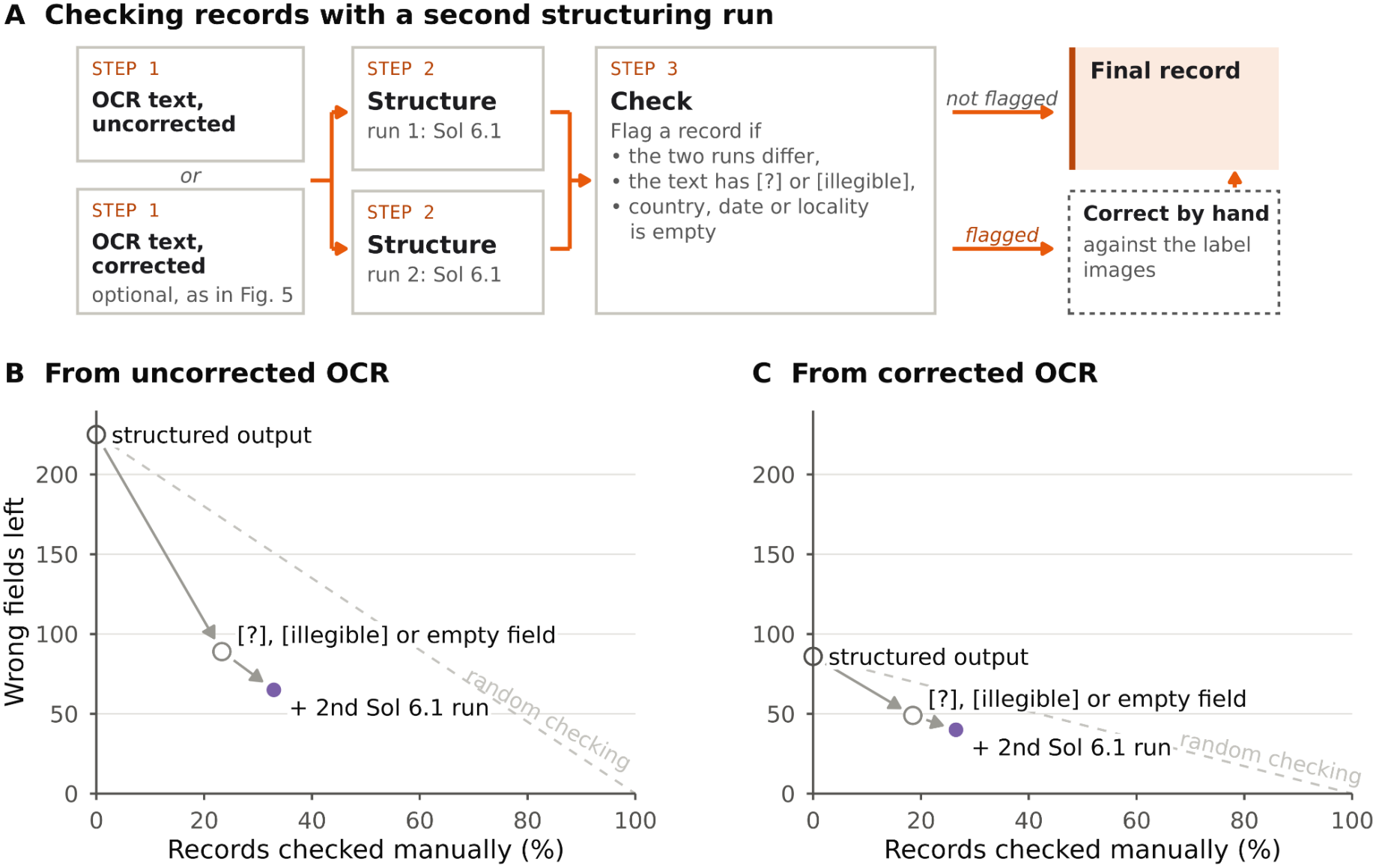
Flagging and checking records after structuring (test set). Records were flagged when their text contained [?] or [illegible], when country, date or locality was empty, or when a second structuring run by Sol 6.1 differed. B starts from uncorrected OCR and C from OCR with flagged labels already corrected (Fig. 5). Dashed lines show checking at random.

### 3.6 Correcting OCR text was the most efficient check, and checking both stages left as few errors as a clean transcription

To compare the two stages, we counted how many labels had to be looked at, since a flagged record is checked against all labels of its specimen. Correcting the flagged OCR text meant reviewing 11% of labels and left 86 wrong fields (Table 3). Checking flagged records instead left a similar number (89) but meant reviewing twice as many labels (22%). Checking at both stages reviewed 36% of labels and left 40 wrong fields (1.5% of all fields), about as few as structuring a clean transcription (44). Checking also removed most errors from handwriting. Without it, 59% of wrong fields came from handwritten labels, and after checking at both stages only 5 of the 40 did. Finally, in small timed tests by one of the authors on 25 specimens each, correcting the Terra 6.1 OCR text against the images lowered the character error rate from 2.70% to 0.95%. It also took 16 s per specimen, against 35–37 s for transcribing the same labels from scratch. On the 25 specimens with the most OCR errors, correcting took 28 s against 37–40 s.

**Table 3.**
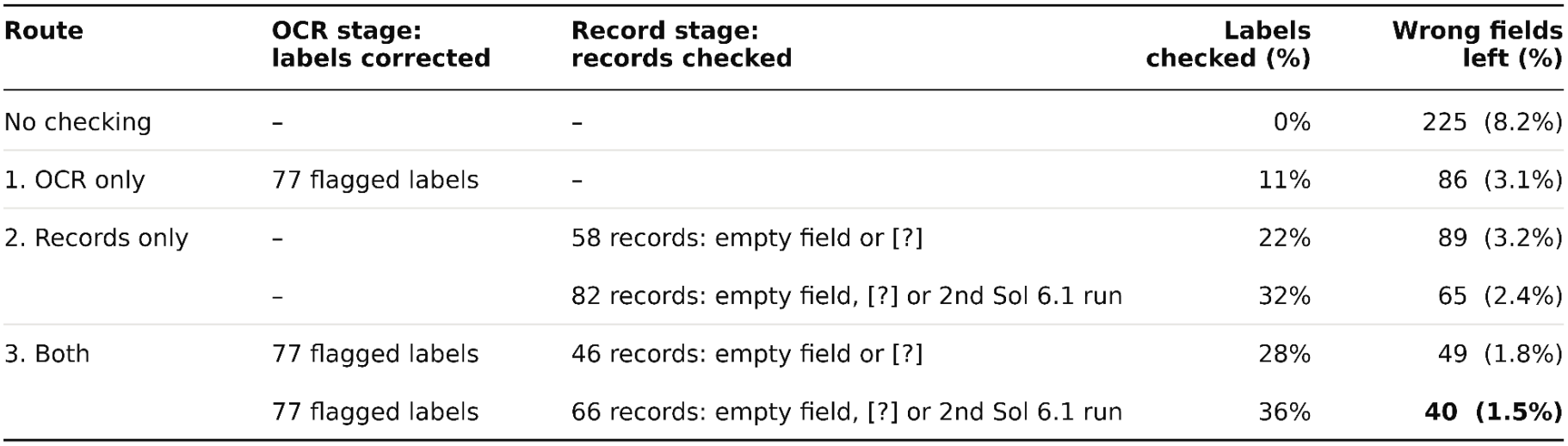
Manual checking at the OCR stage, the record stage or both, and the wrong fields it leaves (test set, 249 specimens, 709 labels, 2,739 fields). Labels checked include all labels of each checked record, and a label checked at both stages counts twice. Checking was assumed to be perfect. Structuring the reference transcription without checking left 44 wrong fields (1.6%).

| **Route** | **OCR stage:<br>labels corrected** | **Record stage:<br>records checked** | **Labels checked (%)** | **Wrong fields left (%)** |
|---|---|---|---|---|
| No checking | – | – | 0% | 225 (8.2%) |
| 1. OCR only | 77 flagged labels | – | 11% | 86 (3.1%) |
| 2. Records only | – | 58 records: empty field or [?] | 22% | 89 (3.2%) |
|  | – | 82 records: empty field, [?] or 2nd Sol 6.1 run | 32% | 65 (2.4%) |
| 3. Both | 77 flagged labels | 46 records: empty field or [?] | 28% | 49 (1.8%) |
|  | 77 flagged labels | 66 records: empty field, [?] or 2nd Sol 6.1 run | 36% | **40 (1.5%)** |

### 3.7 The workflow costs one to two cents per specimen and runs unattended

Time was taken from the run logs and cost from the tokens used, both scaled to 1,000 specimens from the test set. Transcribing and structuring 1,000 specimens with Sol 6.2 (steps 1–2) would take 1.6 h of unattended running and cost USD 12.2, or USD 6.1 with batch processing, in which requests are queued at half price (Fig. 7). Astra 6.2 would take a similar time (1.7 h) but cost almost three times as much (USD 35.1). Terra 6.1 would cost slightly less (USD 10.8) but take more than twice as long (3.8 h). Most of the time and cost came from transcription, and structuring added about 0.3 h and USD 3. Adding the second transcription and second structuring run used for flagging (step 3) would raise this to 5.3 h, if all runs were made one after the other, and USD 23 (USD 11.5 with batch processing), before any manual checking. Transcribing the same specimens by hand, without structuring, would take 9.6 h (net time).

**Figure 7.**
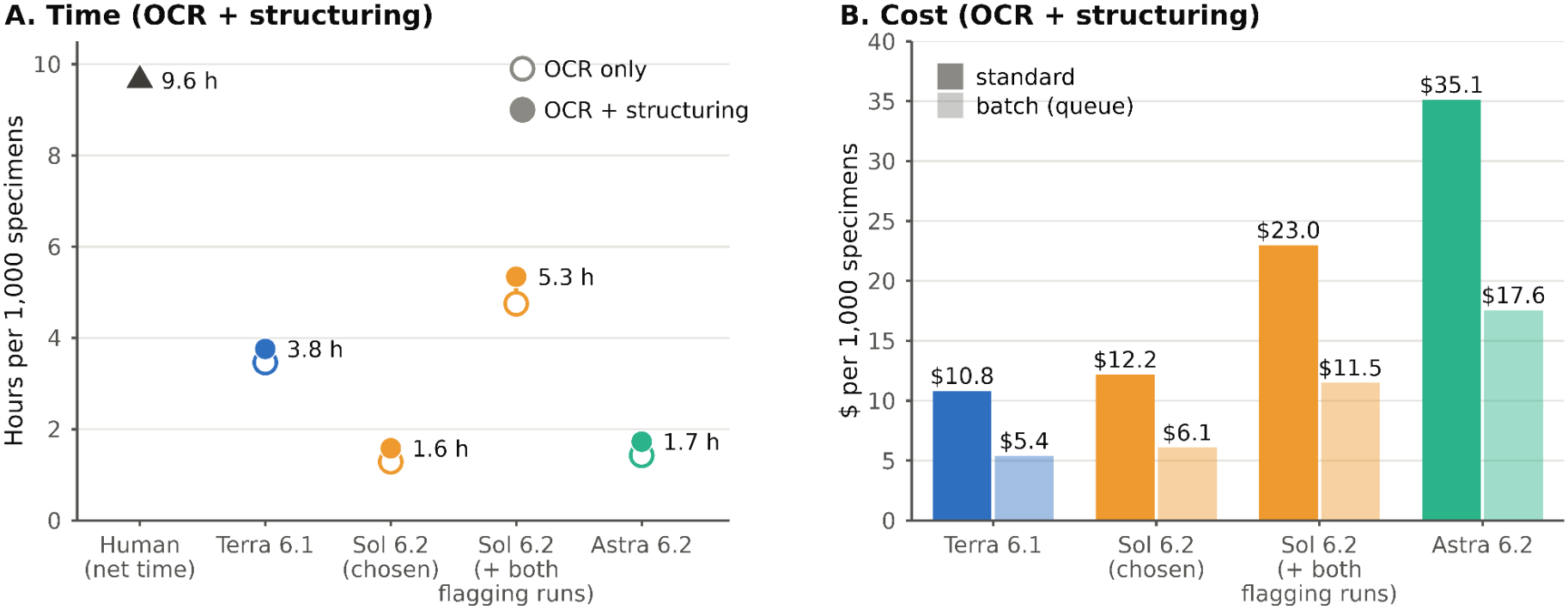
Time and cost per 1,000 specimens, scaled from the test set. In A, open circles show transcription alone and filled circles transcription plus structuring by Sol 6.1. The human value is the net typing time of one blind transcription, without structuring. B shows cost at standard and batch prices.

### 3.8 Test on archival material

To test a different kind of input source, we ran steps 0–3 on six pages of the Lars Ahlmark butterfly archive, each holding one species’ records in lines. Sol 6.2 read 97.5% of characters correctly when word order was ignored, and 90.5% in page order, because one page was read column by column (Fig. S6). All 114 records were returned, with none missing or invented, and 98% of fields (670 of 684) were correct. Twelve of the 14 wrong fields were dates left empty where the date was part of a rearing note, and two were misread handwritten localities. The second reading flagged 22% of records, including all 12 with an empty date, but missed the two misread localities. Typing the pages by hand took 54 min, whereas the workflow took 1.5 min and cost USD 0.23.

## Discussion

### 4.1 Reading, structuring and checking

Vision-language models read typed museum labels almost as accurately as a careful human transcriber, at a machine cost of about USD 23 per 1,000 specimens, including the second runs for flagging. The runs needed no supervision and took about half the net typing time of a human transcriber, which excluded breaks and the structuring of records into fields. A widely used conventional OCR engine, by contrast, misread about half of the characters on the same labels. Handwriting remained the weakest point, accounting for about four in five reading errors. Encouragingly, two inexpensive signals located three quarters of the reading errors while flagging only a tenth of the labels, and checking both the text and the records left as few wrong fields as structuring a clean transcription. The same workflow also read archive pages holding several records each, with 98% of fields correct, in 1.5 min rather than 54 min by hand. Together, these results show that *editha* can turn written biodiversity records into checked, database-ready data quickly and at low cost, with manual effort focused on the small share of records most likely to contain errors.

Reading errors had a far greater effect on the final records than structuring did, because a single misread can spread to several fields (Fig. 5D). Wen (2026) inferred from weak correlations that the language model compensates for reading errors during structuring, but here, where the carry-over was measured directly, it was substantial. Structuring therefore cannot be relied on to repair reading errors, and checking is most efficient on the text itself. Correcting this text was also quick, taking less than half the time of typing the labels from scratch (16 s against 35–37 s per specimen; Section 3.6). A model that builds the record directly from the image (Zacchigna et al., 2026) might avoid the carry-over, but it leaves no transcription to check. Keeping a verbatim transcription has a further advantage, as it preserves the label as written and allows records to be re-interpreted as standards change. Separating reading from structuring thus makes the transcription the most effective, quickest and most lasting point at which to check a record.

The model’s own uncertainty marks caught only a quarter of the reading errors, in line with the finding that vision-language models fill unclear handwriting with plausible text where people would express doubt (Zhang et al., 2026). Variation between runs is usually seen as a problem of these models (Abbad et al., 2026), but here it became a useful signal. Disagreement between two OCR models, together with the uncertainty marks, found three quarters of the reading errors, and disagreement between two structuring runs pointed to doubtful fields (Fig. 6). Because the flags are cheap and the runs need no supervision, each collection can choose how much to check (flagged labels, flagged records or both; Table 3) to suit its goals and budget, with staff time going into correction rather than typing.

Collections can also make their labels easier to read. Since labels have shifted from handwritten to typed over time (Belot et al., 2026), typing new labels will make automated transcription faster and more accurate. Resolution, by contrast, was a minor constraint, as accuracy held at a quarter to half of the original width and upscaling recovered it at the smallest scales (Fig. 3). Object or label detection also needs minimal set-up. In the *editha* Find and crop app (step 0), users annotate, train and crop without code. Twenty annotated images were enough for the NHM photographs, and on a second butterfly collection, as few as ten gave accurate detectors, with little gain beyond 40 (Fig. S3).

### 4.2 Comparison with existing approaches

Most earlier studies scored models against a human transcription (e.g. Turnbull et al., 2025; Wen, 2026; Zacchigna et al., 2026), so the accuracy of a person doing the same task was unknown. Scoring a blind human transcription against the same reference showed that the best models made about twice as many character errors as the person (1.8–2.2% against 0.9%), whereas conventional OCR misread 24% of characters even on typed labels at its best setting. Handwriting is a weak point across studies. Belot et al. (2026) report character error rates of 29% on handwritten and 5% on printed Lepidoptera labels with Google Vision, and 92% on handwritten labels with Tesseract, whereas the vision-language models here misread 7–10% of characters on handwritten labels and less than 1% on typed ones, although the labels differ between studies.

Few earlier workflows measure how well their errors can be found. Wen (2026) flags low-confidence OCR for review without reporting how many errors the flags catch, and VoucherVision raised the number of records processed per hour by 25% while still having a person review every record (Weaver et al., 2023). Guralnick et al. (2024) reconciled the outputs of a rule-based parser and a language model, a precedent for combining two outputs. *editha* instead uses disagreement between outputs to decide which labels need checking, and measures the share of errors caught that way. *editha*’s machine cost of USD 0.01–0.02 per specimen is also around a hundred times lower than published transcription costs, such as £2.60 per herbarium sheet for detailed transcription at the Royal Botanic Gardens, Kew, and £1.18 for staff validation of crowdsourced transcriptions (Walton et al., 2020), although it excludes checking time and the figures differ in currency, year and specimen type.

### 4.3 Limitations and outlook

Several limitations should be considered when applying these results. Most tests used Lepidoptera specimens from the Natural History Museum, London, sampled in blocks of consecutive GBIF records, so collectors and label styles recur and the sample does not represent the museum’s holdings as a whole. The test set was modest (249 specimens), and the archive test covered only six pages. All labels were cropped from photographs of single specimens, so whole-drawer images remain untested, as do non-Latin scripts. The human baseline came from a single transcriber with limited experience of museum transcription. Finally, correction was simulated by assuming that every error on a flagged label was found, checking time was measured only in small tests, and the effect of label-detection errors, such as missed or partly cropped labels, on the final records was not measured. Testing *editha* on other collections, scripts and checking teams is therefore the next step.

*editha* also relies on commercial models that are not open source, which brings three risks. Providers update and retire their models, so the same run may give different results in future. Each image is sent to the provider’s servers, which some collections may not permit. Prices can also change. To reduce these risks, *editha* is not tied to any one model: users can switch to a newer or different model and compare it with the current one on a small set of their own labels before processing a whole collection. Every run is also logged with the model, prompt and settings used, so results can be traced and repeated.

*editha* offers a low-cost, no-code and widely applicable route from text in images to database-ready records. It installs with one click on macOS and Windows and runs in a web browser, so that curators, technicians and volunteers can use it without programming. Its output can follow Darwin Core or any other standard, and the same steps read both specimen labels and archive pages. Much of the world’s biodiversity data is still locked in labels, field notebooks, card catalogues and correspondence that have never been transcribed. By reducing machine costs to about two cents per specimen and directing manual checking to where it is needed, *editha* can help bring these historical records into GBIF and other databases, where they can inform research on how biodiversity has changed over time.

## Data availability, author contributions, acknowledgements

## Acknowledgements

We thank Vaughn Shirey and the McGuire Center for Lepidoptera and Biodiversity, Florida Museum of Natural History, University of Florida, for providing images of *Euphydryas editha* specimens, Britt Andermann, Elias Eljabri, and the Evolutionsmuseet, Uppsala University, for access to the Lars Ahlmark archive. We also thank the Natural History Museum, London, for making its specimen images and records openly available through GBIF. We thank the Montejo-Kovacevich lab for feedback on earlier versions of *editha*.

## Author contributions

Conceptualization: G.M.-K., C.P.

Formal analysis and visualisation: C.P., B.S., K.F.V., G.M.-K.

Funding acquisition: G.M.-K.

Writing, original draft: C.P., G.M.-K.

Writing, review and editing: all authors.

## Data and materials availability

Code, applications and user guide are available at https://github.com/montejo-kovacevich-lab/editha and archived at Zenodo ([DOI tbc]). The NHM benchmark (label crops, reference transcriptions, reference records and scoring scripts), the archive pages and all run logs are archived at Zenodo ([DOI tbc]). Specimen records are from GBIF (https://doi.org/10.5519/qd.q7pi2m43, accessed 28/09/2026).

