## Supplementary Information for "*editha*: a low-cost, no-code workflow for digitising written biodiversity records with vision-language models"

### Part A. Supplementary Methods (Appendices S1–S7)

#### Appendix S1. Software, requirements and run logs

**Components.** Step 0 (folder `0-find-and-crop` of the repository) is a Streamlit application written in Python (version 3.10 or later). It uses Streamlit 1.59.0, Ultralytics 8.4.90, OpenCV and Pillow 12.3.0 (with starlette < 1.8). Steps 1–3 (folder `1-3-read-and-check`) are combined in a single HTML file that runs in a web browser without installation, and each step is also available as a separate page. It has a simplified mode and an "Export run info" button. All analyses used *editha* release [v1.0], archived at Zenodo ([DOI tbc]). Results, prompts and settings are kept in the browser’s local storage until the user clicks “Start over”.

**Table S1.** What the user provides and receives at each step of *editha*. File names follow the repository.

| Step | Runs in | User provides | User does | Output |
| --- | --- | --- | --- | --- |
| 0 · Find & crop (optional) | Streamlit app on the user’s computer | Folder of images | Draws boxes on a sample of images, trains the detector, applies it to all images | One PNG per detected object, cropped from the full-resolution image with a 10 px margin |
| 1 · Transcribe | Web page in a browser | Images or crops, API key | Chooses model, prompt, image detail, preprocessing and reasoning effort | CSV with one row per image (Specimen.image, Image.name, Segments, Model, original and sent image size), run info |
| 2 · Structure | Web page in a browser | Step 1 CSV, API key | Chooses model, fields and one or several records per image | Darwin Core CSV with a Tags column, run info |
| 3 · Check | Web page in a browser | Step 2 CSV, folder of crops, optional specimen images, API key | Runs the second transcription (parse 2) and second structuring (parse 3), reviews and corrects flagged records next to their images | Corrected CSV, parse 2 and parse 3 CSVs, comparison CSV with agreement rates per field, run info |

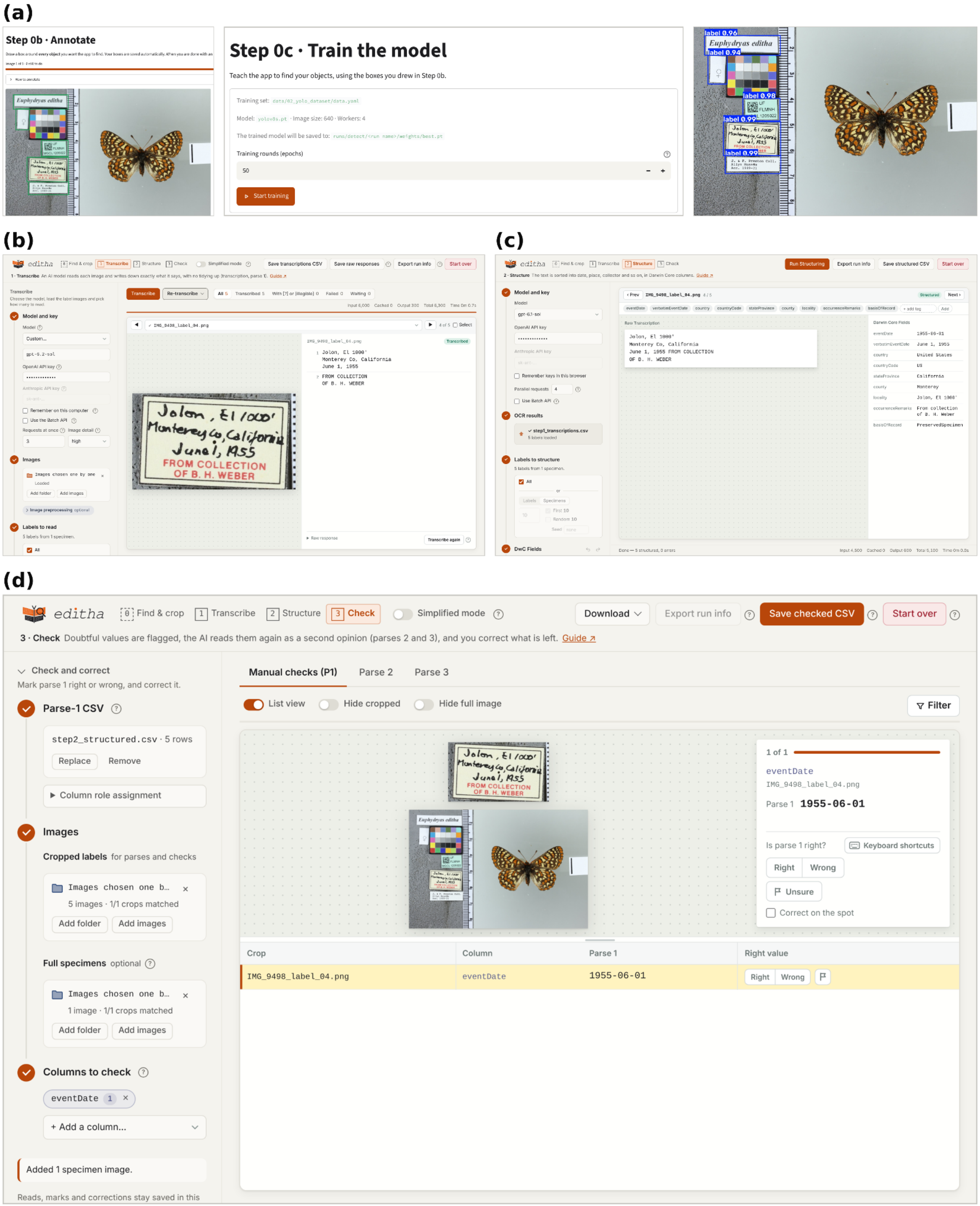


**Figure S1.** The *editha* interfaces, shown for one Euphydryas editha specimen. (a) Step 0, Find and crop: drawing boxes around labels, training the detector and the detected labels with their confidence scores. (b) Step 1, Transcribe: model and settings (left) and a label with its verbatim transcription. (c) Step 2, Structure: the transcription and the Darwin Core fields returned for it. (d) Step 3, Check: a value marked for checking, shown next to its label crop and the full specimen image.

**Installation.** Python is installed with the standard graphical installer from python.org (on Windows, with “Add Python to PATH” ticked). The repository provides a one-click installer for macOS and Windows that installs the required packages (about 2 GB) and a launcher that starts the application in the web browser. Users comfortable with a command line can instead install the packages from requirements.txt and run `python -m streamlit run app.py`.

**Hardware.** All step-0 processing runs on the user’s computer, so training and detection time depend on the hardware. The learning-curve detectors were trained on an Apple-silicon Mac using its built-in graphics processor (Ultralytics device setting `mps`, 4 data-loader workers, MacBook Pro with M4 chip and 24 GB memory). No separate graphics card was needed.

**Model providers.** Steps 1–3 send requests directly from the browser to the OpenAI or Anthropic API with the user’s own key. There is no *editha* server, so images processed in steps 1–3 go only to the chosen provider, whereas images in step 0 never leave the user’s computer. Requests are charged per token at the provider’s prices (Table S3). For OpenAI models, steps 1 and 2 can also be sent through the Batch API at half price, with results returned within 24 h.

**Run logs.** The page exports a run-info text file for each step. It records the app version, the export time, the counts of images sent, transcribed, failed and marked [?] or [illegible], the input, cached and output tokens per model and per task, the start and end time and model of every run, the settings used (model, preprocessing, image detail, prompt and which labels were read) with the list of images, and the full text of every prompt. Step 3 also records the agreement between the first and second readings for each checked field. These files were used for all time and cost estimates in this study and are archived with the data.

**Use of AI tools.** The code of the applications was written with the assistance of Claude (Anthropic; Claude Sonnet 5.5). Draft structured reference records were prepared with Claude (Anthropic) and every record was then checked by hand (Section 2.5). The authors take responsibility for all code and text.

### Appendix S2. Specimen sampling, dataset and reference transcription

**Query.** Records came from the Natural History Museum (London) specimen dataset on GBIF, queried through the GBIF occurrence API. Records were filtered to preserved Lepidoptera with a whole-specimen image, locality information and a species-level name. The species-level filter applied to the GBIF record only and did not ensure that a species name was written on the labels.

**Sampling.** Candidates were collected in pages of 100 records. For each page, a value of the GBIF year field was chosen at random, weighted by its number of records, and one of the first 20 pages for that year was drawn at random, because later pages were slow to retrieve. This was repeated until the pool held 1,000 records. The pool was shuffled (seed 42) and downloaded in that order until 300 images had been retrieved. Candidates therefore came from blocks of consecutive records within 11 values of the year field, so the sample is clustered and not representative of the collection. The query was limited to GBIF years 1700–1999, but the sample is not treated as representing this period, because the year field did not reliably reflect the collection date.

**Images.** Full-resolution images were downloaded from the NHM image server on 28 September 2026 (data source: 10.5519/qd.q7pi2m43). Images shorter than 3,000 px on the long side were replaced by the next candidate. Of 321 attempts, 300 succeeded and 21 failed. Images measured 3,456 × 5,184 px (289) or 8,688 × 5,792 px (11). Images were rotated automatically, using the ruler as a reference, so that the label text lay upright, and incorrectly rotated images were fixed by hand.

**Crop tags.** Every crop was tagged by hand for writing type (typed 587, mixed 175, handwritten 99), crop quality (clean 853, fragmented 5, several labels in one crop 3) and blurriness (sharp 673, slightly blurry 86, blurry 102). Writing type was used to stratify the split and the results. Crop quality and blurriness are descriptive only.

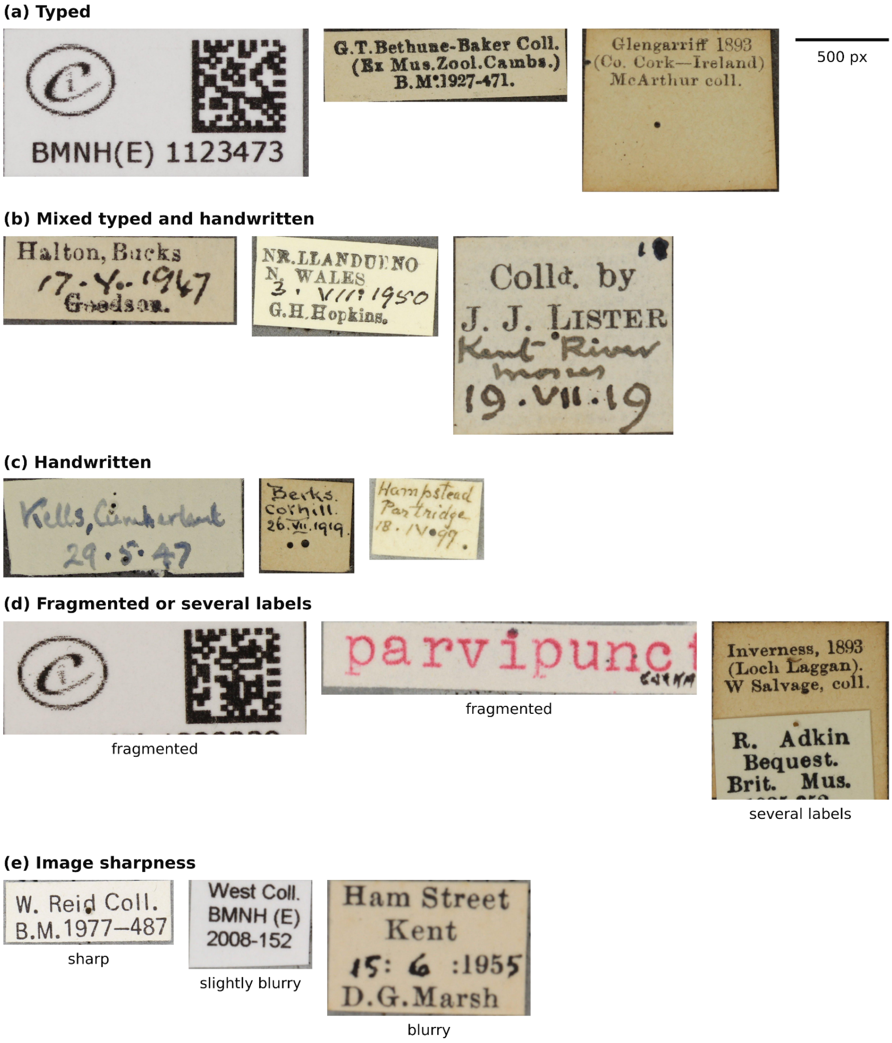


**Figure S2.** Examples of label crops from the NHM case study, at the resolution sent to the model and at the same scale. All crops are from the development set, except the crop holding several labels in (d), which is from the test set.

**Metadata.** GBIF fields were saved for each specimen, including catalogue number, scientific name, event date, locality, country, coordinates, collector and image identifier. GBIF records informed the reference transcriptions and records but were not used directly as ground truth.

**Development and test split.** Specimens were split at random (seed 1), keeping all labels of a specimen in the same set. Strata were the specimen’s writing group (any handwritten label, any mixed label, or typed only), and development specimens were allocated in proportion to group size. The development set held 50 specimens and 141 crops (typed 96, mixed 29, handwritten 16) with 47 dates. The test set held 249 specimens and 720 crops (typed 491, mixed 146, handwritten 83) with 234 dates. Eleven test crops showed only a scale bar and were left out of all measures.

**Table S2.** Composition of the development and test sets. Counts are label crops unless stated otherwise. Writing type was used to stratify the split. Crop quality and blurriness are given for the whole sample only.

| | Development | Test | Total |
| --- | --- | --- | --- |
| Specimens | 50 | 249 | 299 |
| Label crops | 141 | 720 | 861 |
| Typed | 96 | 491 | 587 |
| Mixed | 29 | 146 | 175 |
| Handwritten | 16 | 83 | 99 |
| Crops without text | 3 | 11 | 14 |
| Dates in reference | 47 | 234 | 281 |
| Crop quality: clean / fragmented / several labels | | | 853 / 5 / 3 |
| Blurriness: sharp / slightly blurry / blurry | | | 673 / 86 / 102 |

**Blind transcription details.** Labels appeared in file-name order, grouped by specimen. The development transcription was not timed. The strings “BMNH(E)” and “NHMUK” were pasted rather than typed.

**Human transcription tool.** The blind transcription was made in a single-file HTML page that showed one crop at a time next to the full specimen image and recorded the text and the active time per label. The timer paused when the page lost focus or when the transcriber paused it. The page is available in the repository.

**Reference transcription.** The reference was built by checking the blind transcription against the label image, the GBIF record and information repeated across the labels of the same specimen. GBIF values were taken as correct unless they clearly contradicted the label. Characters that remained unreadable after checking were marked [?] or [illegible] in the reference and excluded from scoring (Appendix S6). No model output was used to build the reference. On the development set only, crops where all model runs agreed on a reading that differed from the reference were re-checked against the image, so model output could prompt a re-check but never supplied a reading. This applied to 2 of 141 crops, and 1 reading was changed.

#### Appendix S3. Label detection with YOLO

**The Streamlit app.** Step 0 is a Streamlit app, an open-source Python framework for interactive data applications. The app runs as a local server on the user’s own computer and opens in a web browser, so it works on any operating system with Python and the required packages installed. Annotation, training, detection and cropping all run on the user’s hardware, so no images are uploaded and processing time depends on the computer used.

**Why detection rather than segmentation.** YOLO can perform object detection, which draws a rectangle (bounding box) around each object, or instance segmentation, which outlines its exact shape (Ultralytics, 2024a). Segmentation is useful when the shape or area of an object matters, but training it requires drawing a polygon around every object. Detection only requires a rectangle, which is much faster to annotate. Because *editha* only needs to locate and crop each text-bearing object, detection was used.

**Choice of model.** YOLOv8 is available in five sizes (n, s, m, l and x) with increasing numbers of parameters (Ultralytics, 2024a). YOLOv8s was chosen as a balance between speed and accuracy (Saleh & Mat Isa, 2026) that runs without a separate graphics card (Appendix S1).

**Detection accuracy.** Detectors were evaluated by mAP50–95. Intersection over union (IoU) measures the overlap between a predicted box and the annotated box, from 0 (no overlap) to 1 (perfect overlap) (Ultralytics, 2024b). Precision is the proportion of predicted boxes that are correct (Ultralytics, 2024c). mAP50–95 averages the mean average precision over ten IoU thresholds from 0.50 to 0.95, so it rewards both finding each object and placing its box precisely (Moreni et al., 2023; Ultralytics, 2024d). No general threshold for acceptable performance exists, because it depends on how variable the objects are and on what the detector is used for.

**Learning-curve dataset.** The Euphydryas editha images from the McGuire Center for Lepidoptera & Biodiversity (Florida Museum of Natural History, University of Florida) contain labels that follow a fixed pattern, such as species name and occurrence identifier, alongside labels that vary in colour, orientation and size, some of them handwritten. Some images also show butterfly wings. All labels in 698 images were annotated as the pool for training and validation, and a separate set of 100 images was annotated as a common test set. The images are used with permission. They are not yet public and will be archived on acceptance.

**Learning-curve training.** Detectors were trained on 10, 20, 40, 80 and 160 images, with three replicates per size. For each replicate, images were drawn at random from the pool and split 80:20 into training and validation sets. Splits were drawn with a script that records its random seed (prepare_random_split.py). Detectors were trained from the COCO-pretrained YOLOv8s weights at an image size of 640 px for up to 150 epochs, with an early-stopping patience of 50 epochs, and evaluated on the held-out test images with the Ultralytics validation command. Training curves and per-replicate values are shown in Fig. S3.

**NHM detector.** The COCO-pretrained YOLOv8s model was fine-tuned with one class on 66 label boxes in 20 images (16 for training and 4 for validation), for 50 epochs at an image size of 640 px (training seed 0). It was run on the rotated images at 1,024 px. Boxes with a confidence of at least 0.90 were cropped from the full-resolution images with a 10 px margin, clipped at the image edges, and saved as PNG files. One specimen had no detection with a confidence of at least 0.90 and was excluded, leaving 861 crops from 299 specimens.

### Appendix S4. Transcription prompts and settings

**Request format.** Each request contained the model, the prompt, a short instruction and the image with detail set to “high”. Reasoning effort was medium unless stated otherwise. Temperature, output length and all other generation parameters were left at the provider’s defaults. The JSON output format was requested in the prompt rather than enforced by the API. Model identifiers, dates of use and prices are given in Table S3. The page sent three labels at a time, so up to three were transcribed at once.

**Table S3.** Models used in this study, with their API identifiers and standard prices in USD per million tokens (OpenAI pricing page, accessed 12 and 24 November 2026). Batch prices are half the standard price. Cached input tokens were priced as normal input, so costs are approximate. Dates of use are taken from the run logs.

| Short name | API identifier | Used for | Input | Output | Dates of use |
| --- | --- | --- | --- | --- | --- |
| Terra 6.1 | gpt-6.1-terra | Transcription (frozen setting); second transcription for flagging | 1.00 | 5.00 | 10–25 November 2026 |
| Sol 6.1 | gpt-6.1-sol | Transcription (development); structuring (frozen setting, low effort) | 2.00 | 10.00 | 9–27 November 2026 |
| Astra 6.0 | gpt-6-astra | Transcription and structuring (development) | 10.00 | 50.00 | 10–27 November 2026 |
| Luna 6.0 | gpt-6-luna | Transcription and structuring (development) | 0.10 | 0.50 | 10–25 November 2026 |
| Sol 6.2 | gpt-6.2-sol | Transcription (final workflow); structuring (development); archive pages | 2.00 | 10.00 | 24 November – 1 December 2026; archive pages 10–11 December 2026 |
| Astra 6.2 | gpt-6.2-astra | Transcription (most accurate option); structuring (development) | 8.00 | 40.00 | 24 November – 1 December 2026 |

**Image size sent to the model.** At “high” detail, OpenAI’s patch-based models shrink an image only if it exceeds 2,500 patches of 32 × 32 px (some models also cap the longest side at 2,048 px) and never enlarge it. Of the models used here, only Astra 6.0 is listed in the provider’s documentation (OpenAI, 2026; accessed 10 November 2026). All crops were within 2,500 patches, and input-token counts closely matched those predicted for unshrunk crops. This is consistent with the models receiving the crops at their original size, although token counts cannot confirm the image dimensions used internally.

**Prompts.** Prompts were tested on Sol 6.1 at original image size, with two runs each (Fig. S4; full texts in the repository).

- Prompt 00 (baseline) asked only for an exact transcription without correction or expansion, with [?] for each unreadable character and [illegible] where nothing can be read, returned as a JSON list of text segments.
- Prompt 01 added general guidance (labels may be typed, handwritten or mixed; take particular care with handwriting; check Roman-numeral dates; keep abbreviations as written; do not autocorrect) and one line of collection-specific context (Lepidoptera labels from the NHM, London).
- Prompt 02 was a full rewrite with detailed rules on uncertainty and on reading only what is visible.
- Prompt 03 added only the uncertainty section of prompt 02 to prompt 01.
- Prompt 04 added only the rule of prompt 02 that visual evidence overrides plausibility.
- Prompt 05 was prompt 01 without the collection context, and was used in all further tests.

**Preprocessing.** Here, upscaling doubled the width and height of each crop with Lanczos resampling. Autocontrast stretched the contrast of each image, ignoring the darkest and brightest 0.5% of pixels. Both were tested separately and combined on Sol 6.1, and separately on Terra 6.1. Neither step improved accuracy by more than the variation between runs.

**Resolution and reasoning effort.** Crops were downscaled to 0.10–0.75× of their original size (about 83 px/mm$^{-1}$) with Lanczos resampling and transcribed twice at each scale with Terra 6.1 and Sol 6.1. At 0.15× and 0.10× the downscaled crops were also upscaled 2× before sending. Reasoning effort was tested with Terra 6.1 at low, medium and high at original size, and at low and medium at 0.15×. Sol 6.2 and Astra 6.2 were tested in the same way after the freeze (low and high effort at original size, low at 0.15×).

**Decision rule.** Differences smaller than about 0.5 points of character error rate or three correct dates, the spread observed between repeated runs, were treated as run-to-run variation.

### Appendix S5. Structuring prompt and runs

Each record had 11 Darwin Core fields: catalogNumber, collectionCode, eventDate, verbatimEventDate, recordedBy, country, countryCode, stateProvince, county, locality and verbatimLocality. All labels of a specimen were sent in one request, in file-name order, with the built-in prompt of step 2, unchanged and without examples (full text in the repository). Verbatim fields copied the label text exactly. Dates were given in ISO 8601 format, with numeric dates read as day–month–year, Roman numerals and month names read as months, and two-digit years left unexpanded. Country, country code and state or province could be inferred from an unambiguous place name, whereas county was filled only when a county name or standard abbreviation was written. Accession, registration and sale numbers and dates were ignored, and collectors were taken only from the locality and date label.

On the development set, Terra 6.1, Sol 6.1, Astra 6.0 and Luna 6.0 were run twice at low, medium and high reasoning effort on both the reference transcription and OCR text (48 runs). Sol 6.2 and Astra 6.2 were later tested on the reference transcription at low and medium effort and did not change the choice. On the test set, the reference transcription was structured three times, the first OCR run of each model three times and every further OCR run once.

Reference records were drafted with Claude (Anthropic) from the reference transcription, applying the same rules, and every record was checked by hand against the label images and GBIF in a page that showed only the images, transcriptions, draft record and GBIF record. On the test set this check left 209 records unchanged, changed 33 and marked seven as unsure. Countries inferred from a place name were recorded, and places with a well-known namesake abroad were flagged.

### Appendix S6. Scoring rules

Before scoring, transcribed segments were joined, text was lower-cased, whitespace, punctuation and symbols were removed, and superscript characters were converted to plain forms. The NHM logo on barcode labels was not treated as label text. Texts were aligned by edit distance. A run of [?] or an [illegible] was treated as a span of unknown length, and the reference characters it covered were left out of the character error rate. Where the reference itself had such a span, the transcriber's characters there were excluded.

Dates were detected in the reference when they followed a day–month–year, month–year or year-only pattern, with the month as a number, Roman numeral or name, and a two- or four-digit year. A year followed by a hyphen and a number (e.g. 1947-114) was treated as an accession code. Each date was scored as correct, wrong, uncertain (correct parts but containing [?]) or missing, and only correct dates counted. All-numeric dates were read as day–month–year. Words exact is the percentage of reference words, other than dates and words containing [?], transcribed without error.

Structured fields were normalised before comparison, ignoring case and punctuation in names and places, treating, for example, "UK" and "United Kingdom" as the same country, and accepting the same collectors in any order. County and locality values copied without expanding abbreviations (e.g. "Bucks") were counted as correct, and results were recalculated with these counted as wrong to check that the conclusions did not change. A field that was not correct was attributed, in this order, to (1) an OCR misreading of the field's own text, (2) a structuring error that also occurred on clean text, (3) an OCR misreading elsewhere on the specimen, or (4) otherwise a structuring error. All measures were pooled over labels or fields. Confidence intervals came from 2,000 specimen resamples (seed 1), and models were compared with 10,000 paired resamples. Running times were measured on one fixed connection (about 880 Mbps). Time and cost per 1,000 specimens were scaled from the test set, with a mean of 55 characters per specimen.

### Appendix S7. Archive pages

Pages were cropped to their text block in step 0 with a detector trained on three of the six pages. Records were structured into six fields (catalogNumber, locality, stateProvince, eventDate, a collector code and scientificName). In step 3, the second reading was asked for locality and date only, and a record was flagged when either differed from the first reading or was empty. The reference was typed line by line before any model was run, and 13 typing errors affecting 18 of 2,432 characters were later corrected against the scans.

### Part B. Supplementary Results (Figs S3–S6, Table S4)

#### Supplementary figures

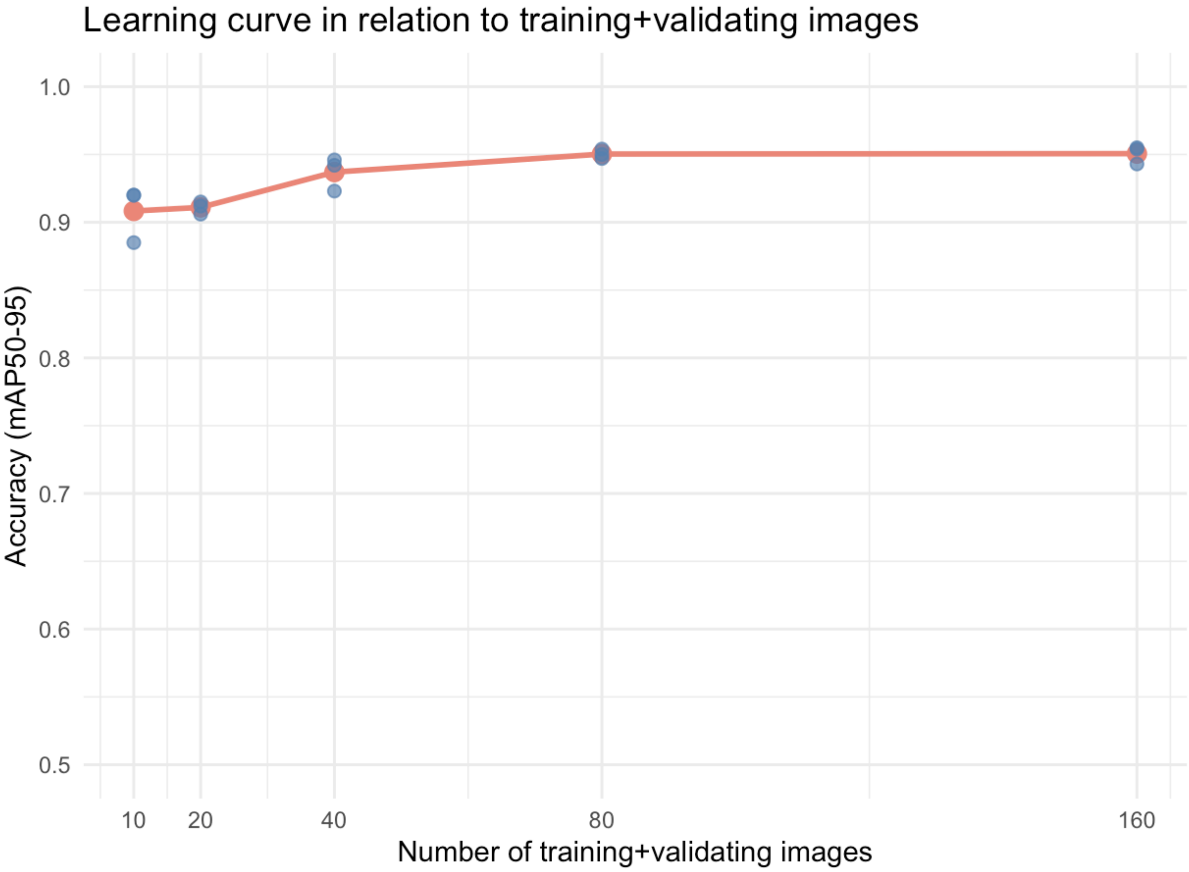


**Figure S3.** Accuracy of the label detector against the number of annotated (training and validation) images. Detectors were trained on 10–160 images of Euphydryas editha specimens (McGuire Center for Lepidoptera & Biodiversity; Florida Museum of Natural History, University of Florida), three times per size with different images, and tested on the same 100 held-out images. Accuracy is mAP50–95, which rewards both finding each label and drawing its box tightly.

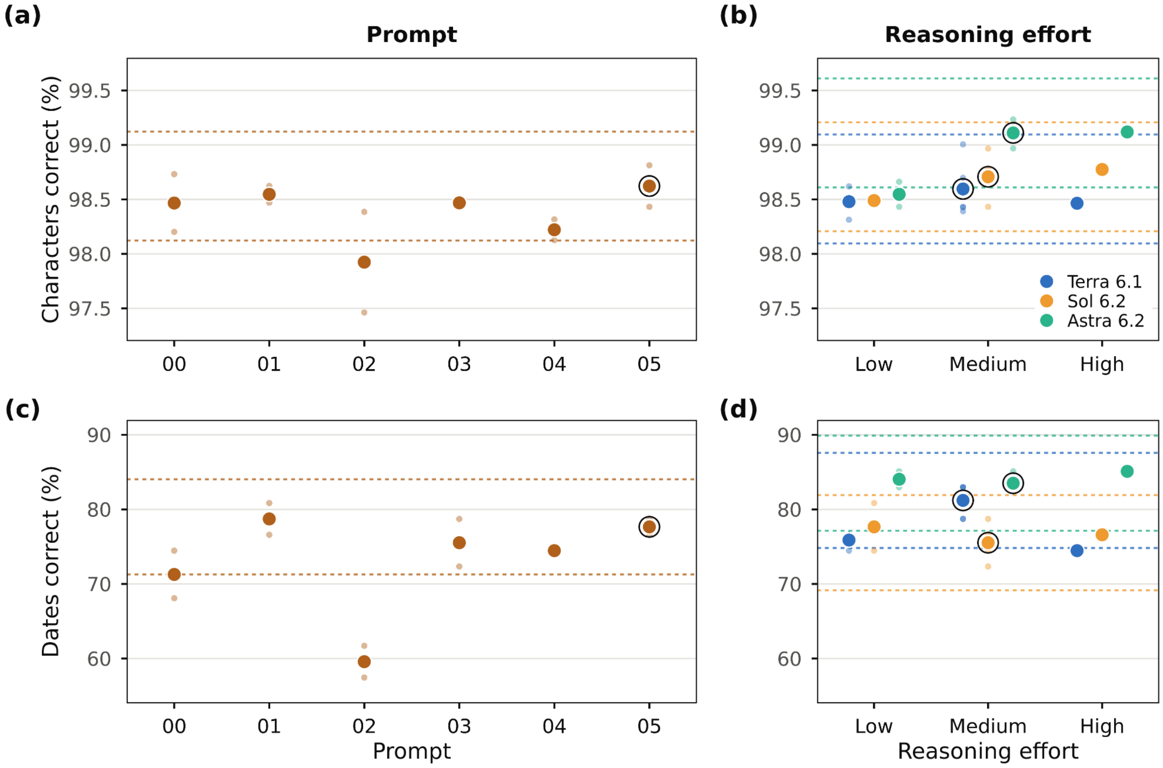


**Figure S4.** Sensitivity of transcription accuracy to the prompt and the reasoning effort (development set, 141 labels). (a, c) Prompts 00 to 05 with Sol 6.1 at medium effort. (b, d) Low, medium and high effort with prompt 05. Top, characters correct; bottom, dates correct by meaning ($n = 47$). Large points are means and small points single runs; ringed points are the settings kept. Dashed lines mark the kept setting ±0.5 points (characters) or ±3 dates, the run-to-run variation.

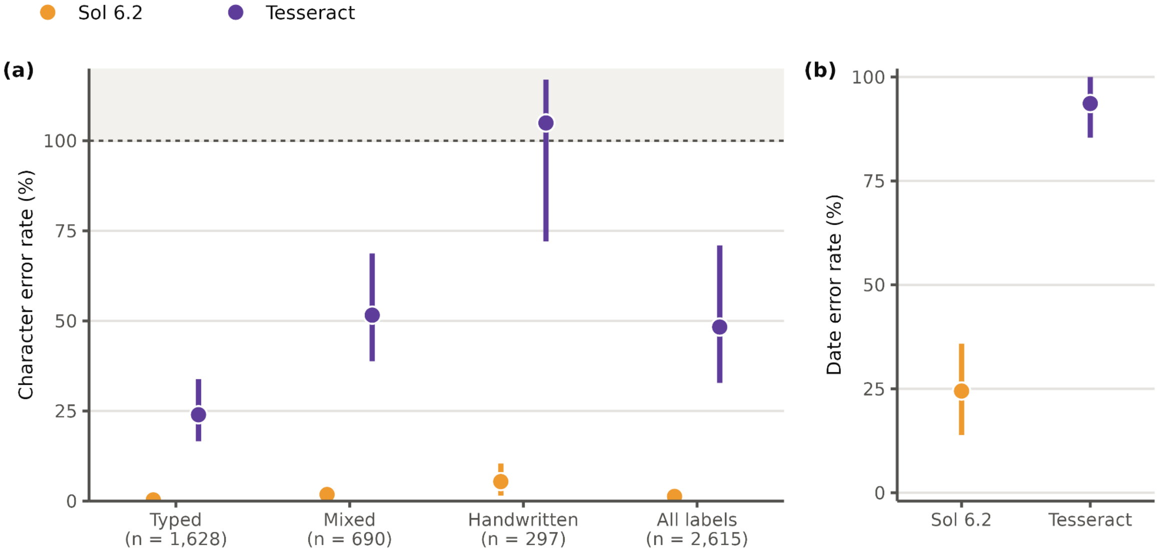


**Figure S5.** Sol 6.2 compared with Tesseract on the development set (141 labels). (a) Character error rate by writing type (n, characters); values above 100% (more characters wrong or added than the labels hold) are compressed into the shaded band. (b) Date error rate (dates not correct by meaning; n = 47). Sol 6.2, mean of four runs with prompt 05; Tesseract 5.3.4, its best of four settings (no preprocessing, each label read as one block of text; Table S4). Lines are 95% confidence intervals from resampling specimens.

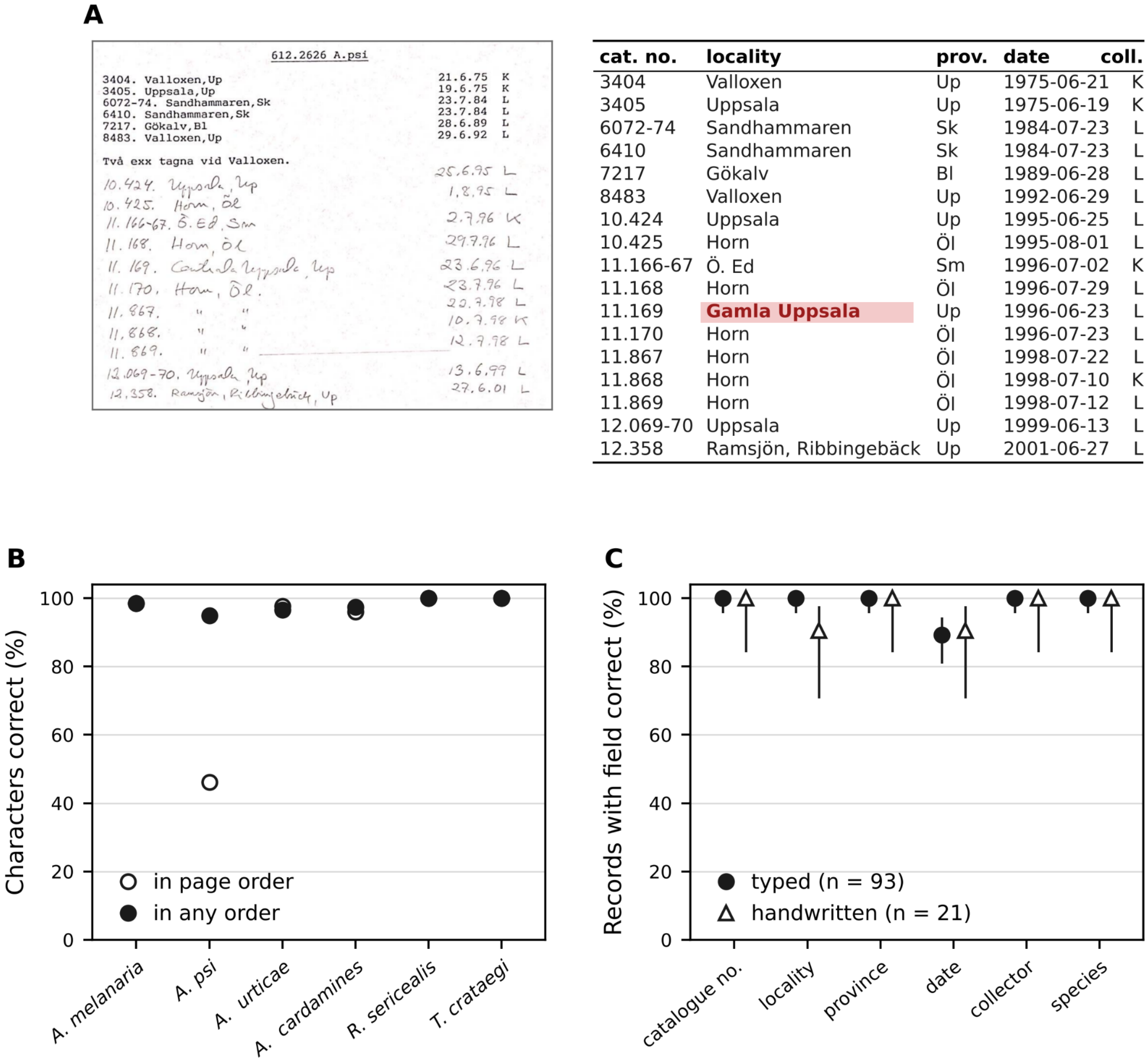

**A**

612.2626 A.psi

| | | | |
| --- | --- | --- | --- |
| 3404. | Valloxen,Up | 21.6.75 | K |
| 3405. | Uppsala,Up | 19.6.75 | K |
| 6072-74. | Sandhammaren,Sk | 23.7.84 | L |
| 6410. | Sandhammaren,Sk | 23.7.84 | L |
| 7217. | Gökalv,Bl | 28.6.89 | L |
| 8483. | Valloxen,Up | 29.6.92 | L |

Två exx tagna vid Valloxen.

| | | | |
| --- | --- | --- | --- |
| 10.424. | Uppsala, Up | 25.6.95 | L |
| 10.425. | Horn, Öl | 1.8.95 | L |
| 11.166-67. | Ö. Ed, Sm | 2.7.96 | K |
| 11.168. | Horn, Öl | 29.7.96 | L |
| 11.169. | Centrala Uppsala, Up | 23.6.96 | L |
| 11.170. | Horn, Öl. | 23.7.96 | L |
| 11.867. | " " | 22.7.98 | L |
| 11.868. | " " | 10.7.98 | K |
| 11.869. | " " | 12.7.98 | L |
| 12.069-70. | Uppsala, Up | 13.6.99 | L |
| 12.358. | Ramsjön, Ribbingebäck, Up | 27.6.01 | L |

| cat. no. | locality | prov. | date | coll. |
| --- | --- | --- | --- | --- |
| 3404 | Valloxen | Up | 1975-06-21 | K |
| 3405 | Uppsala | Up | 1975-06-19 | K |
| 6072-74 | Sandhammaren | Sk | 1984-07-23 | L |
| 6410 | Sandhammaren | Sk | 1984-07-23 | L |
| 7217 | Gökalv | Bl | 1989-06-28 | L |
| 8483 | Valloxen | Up | 1992-06-29 | L |
| 10.424 | Uppsala | Up | 1995-06-25 | L |
| 10.425 | Horn | Öl | 1995-08-01 | L |
| 11.166-67 | Ö. Ed | Sm | 1996-07-02 | K |
| 11.168 | Horn | Öl | 1996-07-29 | L |
| 11.169 | **Gamla Uppsala** | Up | 1996-06-23 | L |
| 11.170 | Horn | Öl | 1996-07-23 | L |
| 11.867 | Horn | Öl | 1998-07-22 | L |
| 11.868 | Horn | Öl | 1998-07-10 | K |
| 11.869 | Horn | Öl | 1998-07-12 | L |
| 12.069-70 | Uppsala | Up | 1999-06-13 | L |
| 12.358 | Ramsjön, Ribbingebäck | Up | 2001-06-27 | L |



**Figure S6. Accuracy of the Sol 6.2 pipeline on six archive pages (Lars Ahlmark collection, Evolutionsmuseet, Uppsala University).** The pages held 126 lines of text and 114 records. (A) One page and the 17 records returned for it, with the one field marked wrong shaded. (B) Percentage of characters read correctly on each page, scored in page order (open circles) and with words compared in any order (filled circles). (C) Percentage of records with each field correct, for typed ($n = 93$) and handwritten ($n = 21$) lines. Error bars in C are 95% Wilson intervals, which treat records as independent although records on a page share a writer and layout.

### Supplementary tables

**Table S4.** Character error rate by writing type and dates correct for Sol 6.2 and four Tesseract 5.3.4 settings on the development set (141 labels). Tesseract was run as is or preprocessed (greyscale, 2× upscaling, Otsu binarisation), with automatic page layout (default) or each label read as one block of text. Values are means with 95% confidence intervals from resampling specimens.

| | Character error rate (%) | | | | |
| --- | --- | --- | --- | --- | --- |
| **Reader** | **Typed** | **Mixed** | **Handwritten** | **All labels** | **Dates correct (%)** |
| Sol 6.2 | 0.3 (0.1–0.7) | 1.8 (0.7–3.1) | 5.4 (1.5–10.4) | 1.3 (0.7–2.0) | 75.5 (64.1–86.1) |
| Tesseract (default) | 38.1 (31.2–45.1) | 55.9 (46.0–66.2) | 90.2 (80.8–100.0) | 48.7 (43.3–54.1) | 2.1 (0.0–6.5) |
| Tesseract (one block) | 24.0 (16.6–33.8) | 51.6 (38.8–68.7) | 174.1 (72.1–354.1) | 48.3 (32.8–71.0) | 6.4 (0.0–14.6) |
| Tesseract, preprocessed (default) | 62.1 (50.2–74.8) | 69.0 (57.5–81.0) | 100.0 (100.0–100.0) | 68.2 (59.2–77.1) | 2.1 (0.0–6.5) |
| Tesseract, preprocessed (one block) | 60.0 (40.4–84.7) | 86.8 (37.7–181.4) | 317.2 (87.1–713.1) | 96.3 (57.1–150.5) | 8.5 (2.1–17.4) |
